# Distinct developmental origins are linked to differential use of shared transcription factors in zebrafish cerebrospinal fluid-contacting neurons

**DOI:** 10.64898/2026.12.07.771947

**Authors:** Sabrina Pfitsch, Melina Köhler, Mehmet Ilyas Cosacak, Masanari Takamiya, Caghan Kizil, Sepand Rastegar

## Abstract

Kolmer–Agduhr (KA) neurons are GABAergic cerebrospinal fluid-contacting neurons of the spinal cord. In zebrafish, KA′ cells derive from *olig2*-expressing motor neuron progenitors (pMN) and KA″ cells from the lateral floor plate (LFP). Both express the same transcription factors (TFs), including *gata2a*, *gata3*, *tal1* and *tal2*, yet Gata3 and Tal1 are required in KA′ cells and Gata2a and Tal2 in KA″ cells. To address this paradox, we re-analysed single-cell transcriptomes of *sox1a:eGFP*-positive spinal cord cells at 1, 2, 3 and 5 days post-fertilisation and resolved 3,003 KA neurons into KA′ (n=2,074) and KA″ (n=929) cells. Both subtypes shared GABAergic and sensory genes. Among the shared TFs, *gata3*, *sox1a* and *sox1b* were higher in KA′, whereas *gata2a*, *tal1* and *tal2* showed no detectable difference. KA″ neurons retained the floor-plate TFs *foxa2* and *nkx2.2a/b*, differentiated earlier and expressed more of the bHLH inhibitor *id4*, which co-varied with *tal1* and *gata2a*. The main differences were reproduced in an independent atlas, the smaller ones in the same direction without reaching significance; there, pMN-associated precursors preferentially expressed *gata3* and *tal1*, and LFP-associated precursors *gata2a* and *tal2*, matching their genetic requirements. Developmental origin may therefore set the context in which shared TFs act.

**Summary statement:** Two related GABAergic spinal neuron subtypes share a transcription factor repertoire but show distinct early expression patterns that parallel their different genetic requirements.

## Introduction

Defining the mechanisms that generate neuronal diversity is fundamental for understanding how the nervous system is built and how it functions. In the vertebrate spinal cord, gradients of extracellular signals establish combinatorial codes of TFs along the dorsoventral axis, each specifying a distinct progenitor domain and subsequently a distinct neuronal subtype (Jessell, 2000; Dessaud et al., 2008; Sagner and Briscoe, 2019). In this view, a given combination of TFs defines a given neuronal identity.

Kolmer–Agduhr (KA) neurons, also termed cerebrospinal fluid-contacting neurons (CSF-cNs), are a conserved class of GABAergic neurons that reside at the central canal and extend a ciliated apical extension into the cerebrospinal fluid (Djenoune et al., 2014). They express sensory transduction proteins such as the channel Pkd2l1 and act as mechanosensory cells that relay information on spinal curvature to locomotor circuits (Sternberg et al., 2018; Orts-Del’Immagine et al., 2020). In the zebrafish (*Danio rerio*) embryo, KA neurons are organised in two rows. The slightly more dorsal KA′ cells derive from *olig2*-expressing motor neuron progenitors (pMN), whereas the ventral KA″ cells originate from the lateral floor plate (Park et al., 2004; Schäfer et al., 2007; Yang et al., 2010; Huang et al., 2012; Cucun et al., 2024), and the two populations differ in the shape of their apical extension, their axonal projections and their targets (Djenoune et al., 2017). A comparable dual origin has been described for mouse CSF-cNs, which arise from p2/pOL and p3 domains (Petracca et al., 2016). CSF-cNs are found from fish to primates (Djenoune et al., 2014), but their transmitter phenotype is not the same in all vertebrates. In the lamprey, CSF-contacting neurons include a ventral dopaminergic subtype with a motile cilium and a lateral somatostatin-expressing subtype with a sensory cilium (Jalalvand et al., 2022), whereas the spinal CSF-cNs of zebrafish and mouse described so far are GABAergic (Djenoune et al., 2014; Petracca et al., 2016).

Despite these differences, KA′ and KA″ neurons share the general organisation of CSF-contacting neurons, are both GABAergic and express the same set of TFs, including *gata2a*, *gata3*, *tal1*, *tal2*, *sox1a* and *sox1b* (Yang et al., 2010; Andrzejczuk et al., 2018; Gerber et al., 2019; Yang et al., 2020). However, these TFs are not used in the same way in the two cell types. In KA″ cells, Nkx2.2a, Nkx2.2b and Nkx2.9 act upstream of Gata2a, which in turn activates *tal2*, and Tal2 is required for expression of the GABAergic gene *gad1b*; Gata2a and Tal2 are dispensable in KA′ cells, which instead require Olig2 and Gata3 (Yang et al., 2010). Mutant analyses confirmed that Tal1 and Gata3 are required in KA′ but not in KA″ cells, whereas Gata2a is required mainly in KA″ (Andrzejczuk et al., 2018). Thus, TF expression alone does not account for their distinct genetic requirements in KA cells; additional developmental or regulatory context may influence the contribution of individual factors to neuronal subtype specification.

Several non-exclusive explanations for this expression paradox can be envisaged: (i) the shared TFs may be expressed at different levels in the two cell types, (ii) cofactors or repressors may be present in one cell type but not the other, and (iii) the distinct developmental history of the two cell types may provide a different regulatory context (Yang et al., 2020). Previous in situ hybridisation did not reveal differences in *gata2a*, *gata3*, *tal1* or *tal2* expression between KA′ and KA″ cells (Yang et al., 2010; Andrzejczuk et al., 2018), but this colorimetric approach is not quantitative. Expression and genetic requirement are not interchangeable measures of TF activity: regulatory partners, chromatin accessibility and the timing of expression may differ between progenitor domains. Here, we used single-cell RNA sequencing (scRNA-seq) data from the *sox1a:eGFP* line, which labels KA′, KA″ and V2s neurons (Gerber et al., 2019; Chen et al., 2023), to compare the two KA subtypes quantitatively at four developmental stages, to examine their precursors during specification in an independent atlas, and to ask whether the expression data are consistent with these possibilities. Because scRNA-seq measures transcript levels, it cannot by itself test regulatory interactions or chromatin states.

## Results

### Single-cell transcriptomes resolve KA′ and KA″ neurons at four stages

We re-analysed scRNA-seq data of FACS-sorted *sox1a:eGFP*-positive cells from the trunk and tail of zebrafish embryos and larvae at 1, 2, 3 and 5 days post-fertilisation (dpf) (Chen et al., 2023). In that study, the dataset was used to trace the origin of intraspinal serotonergic neurons (ISNs); KA cells were annotated but not analysed further. An overview of the analysis is shown in Fig. S1A. After quality control and joint clustering of 21,426 cells (Fig. S1B), KA neurons were identified as the six clusters in which the CSF-cN marker *pkd2l1* was detected in at least 50% of cells (74–100%, compared with at most 14% in all other clusters); these clusters also expressed *pkd1l2a* (88–100% of cells; Fig. S1C,D). After removal of predicted doublets (2.7% of KA cells), 3,003 KA neurons were retained (14% of all cells; Fig. 1A; Fig. S1C). Each of the six KA clusters contained cells of one subtype and almost exclusively of one stage or of two consecutive stages (Table S1c), so that these clusters reflect subtype and developmental stage rather than heterogeneity within a stage. An overview of the analysis is shown in Fig. S1A.

**Fig. 1.**
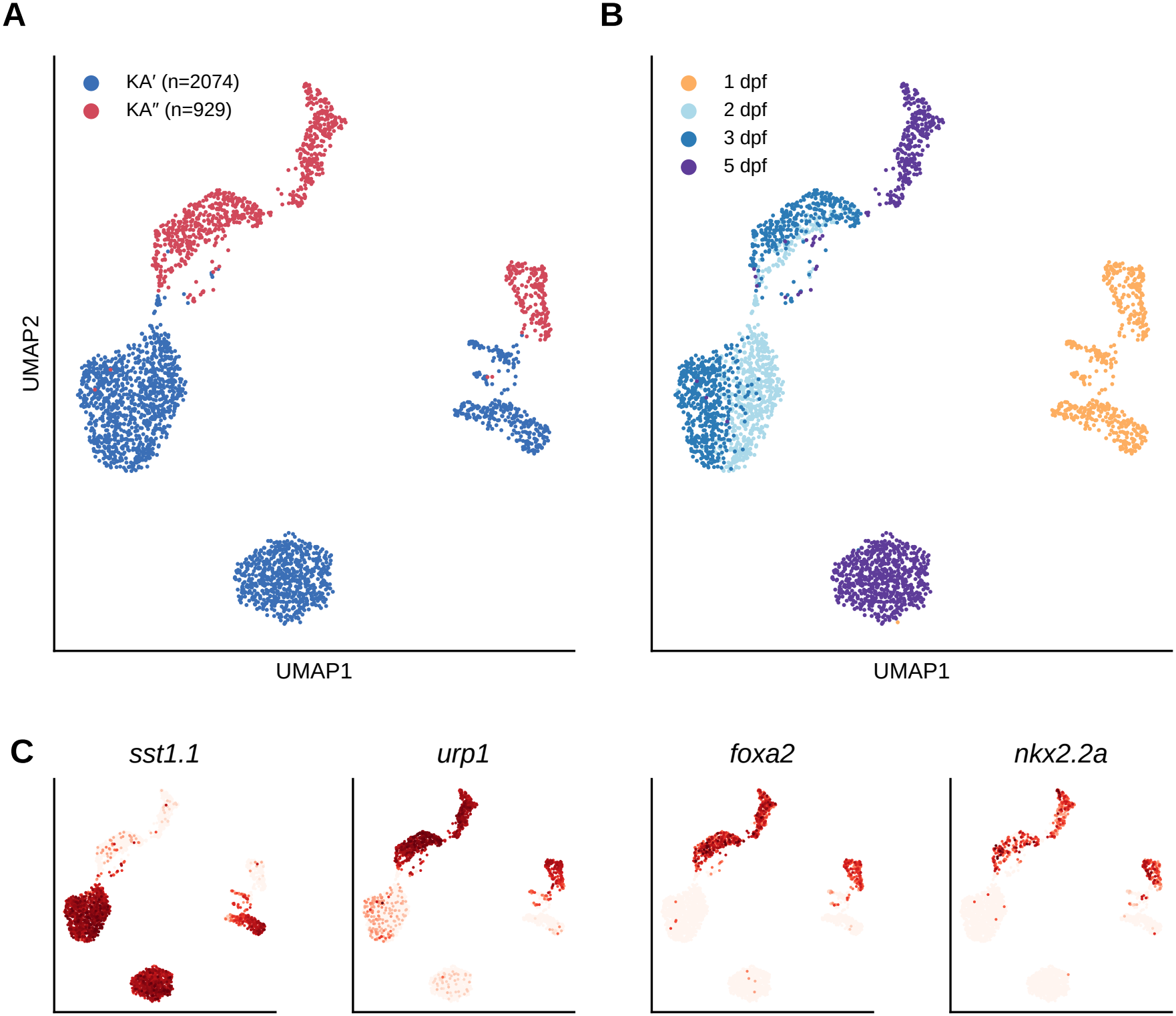
Identification of KA′ and KA″ neurons in *sox1a:eGFP* single-cell transcriptomes. (A,B) UMAP of 3,003 KA neurons from *sox1a:eGFP*-sorted cells at 1, 2, 3 and 5 dpf, coloured by subtype (A) and stage (B). (C) Expression of the KA′ marker *sst1.1*, the KA″ marker *urp1* and the floor-plate TFs *foxa2* and *nkx2.2a*. Colour, log-normalised expression, capped at the 99th percentile of expressing cells.

At every stage, the KA neurons split into two groups (Fig. 1A,B). One group expressed *sst1.1* (97% of cells) but not *urp1*, *nkx2.2a* or *foxa2*; the other expressed *urp1* (98%), *urp2* (98%), *foxa2* (87%) and *nkx2.2a/b* (52%/51%) (Fig. 1C). Because KA″ cells derive from the *nkx2.2*-expressing lateral floor plate (Yang et al., 2010) and *urp1* marks ventral KA″ cells (Chen et al., 2023), whereas *sst1.1* marks dorsal KA′ cells (Djenoune et al., 2017), we assigned the *foxa2*/*nkx2.2*/*urp1*-positive group to KA″ (n=929) and the *sst1.1*-positive group to KA′ (n=2,074; Fig. S1E). This assignment was based on *urp1* and *sst1.1* only (Methods); *foxa2* and *nkx2.2a/b* were not used. *olig2* transcripts were detected in fewer than 2% of KA′ cells, indicating that the pMN signature is not maintained in differentiated KA′ neurons. At 1 dpf, KA″ neurons appeared more mature than KA′ neurons: *gad1b*, *pkd2l1* and the synaptic vesicle gene *sv2a* were detected in 98%, 98% and 93% of KA″ cells, but in 83%, 75% and 67% of KA′ cells. This agrees with the early birth of KA″ neurons, most of which are generated from lateral floor plate progenitors by about 16.5 hours post-fertilisation (hpf) (Huang et al., 2012). From 2 dpf onward, both subtypes expressed these genes at similar levels (Fig. S2A; Table S1). When each subtype at each stage was compared with the other subtype at all stages, the most similar profile was always found at the same stage (for example, KA″ at 1 dpf was most similar to KA′ at 1 dpf, r = 0.88, and less similar to KA′ at later stages, r ≤ 0.73; Table S1d). We therefore found no sign that one subtype resembles a younger or older stage of the other, although stage and sequencing batch cannot be separated in these data.

### KA′ and KA″ share their transmitter and sensory programmes

To compare the two subtypes quantitatively while accounting for stage, we summed the counts of all cells of each subtype at each stage into a single pseudobulk profile, so that each subtype and stage behaves like one bulk RNA-seq sample (Crowell et al., 2020; Squair et al., 2021). We then tested for differential expression with DESeq2, a standard method for bulk RNA-seq data (Love et al., 2014), using stage as a pairing factor, so that genes that change only with developmental age were not counted as differences between the subtypes. Of 7,789 tested genes, 712 differed more than two-fold between the subtypes (|log2 fold change| > 1, adjusted P < 0.05): 396 were higher in KA″ and 316 in KA′ (Table S2). Because there was only one biological sample per stage, this comparison is exploratory and does not capture variability between samples. In addition, the subtypes were defined from the same expression data that were then compared, which can inflate P values (Zhang et al., 2019). We therefore use P values to rank genes rather than as formal tests, and we confirmed the main differences with a marker-gene ranking that does not depend on DESeq2 (Table S2b) and in an independent atlas (see below). Both checks gave the same result. All 712 genes changed in the same direction in the marker-gene ranking (Spearman correlation of fold changes, 0.97), and 596 of them still differed when the 1 dpf cells were left out (Fig. S3A,B; Table S2b). At 1 dpf, 33% of KA′ and 21% of KA″ cells still expressed proliferation genes, compared with at most 1.6% at later stages (Fig. S3C); removing these cells did not change the result (671 of 712 genes). The genes that differ most and their Gene Ontology (GO) terms are shown in Fig. S4 and Table S2c. Despite these differences, the principal genes defining KA identity showed no statistically significant subtype differences in this analysis: the GABA-synthesising enzymes *gad1b* (93% of KA′ versus 95% of KA″ cells) and *gad2* (97% versus 97%), the vesicular GABA transporter *slc32a1* (93% versus 95%) and the sensory channels *pkd2l1* (87% versus 91%) and *pkd1l2a* (98% versus 99%) (Fig. 2A). Over the 2,000 most variable genes, the KA′ and KA″ profiles were more similar to each other (Pearson r = 0.82–0.88 at each stage) than to any other cluster of the dataset (at most 0.79; median 0.30–0.53; Fig. S3D). The main difference in terminal identity was the neuropeptide: *sst1.1* in KA′ and *urp1*/*urp2* in KA″ (Fig. 2A).

**Fig. 2.**
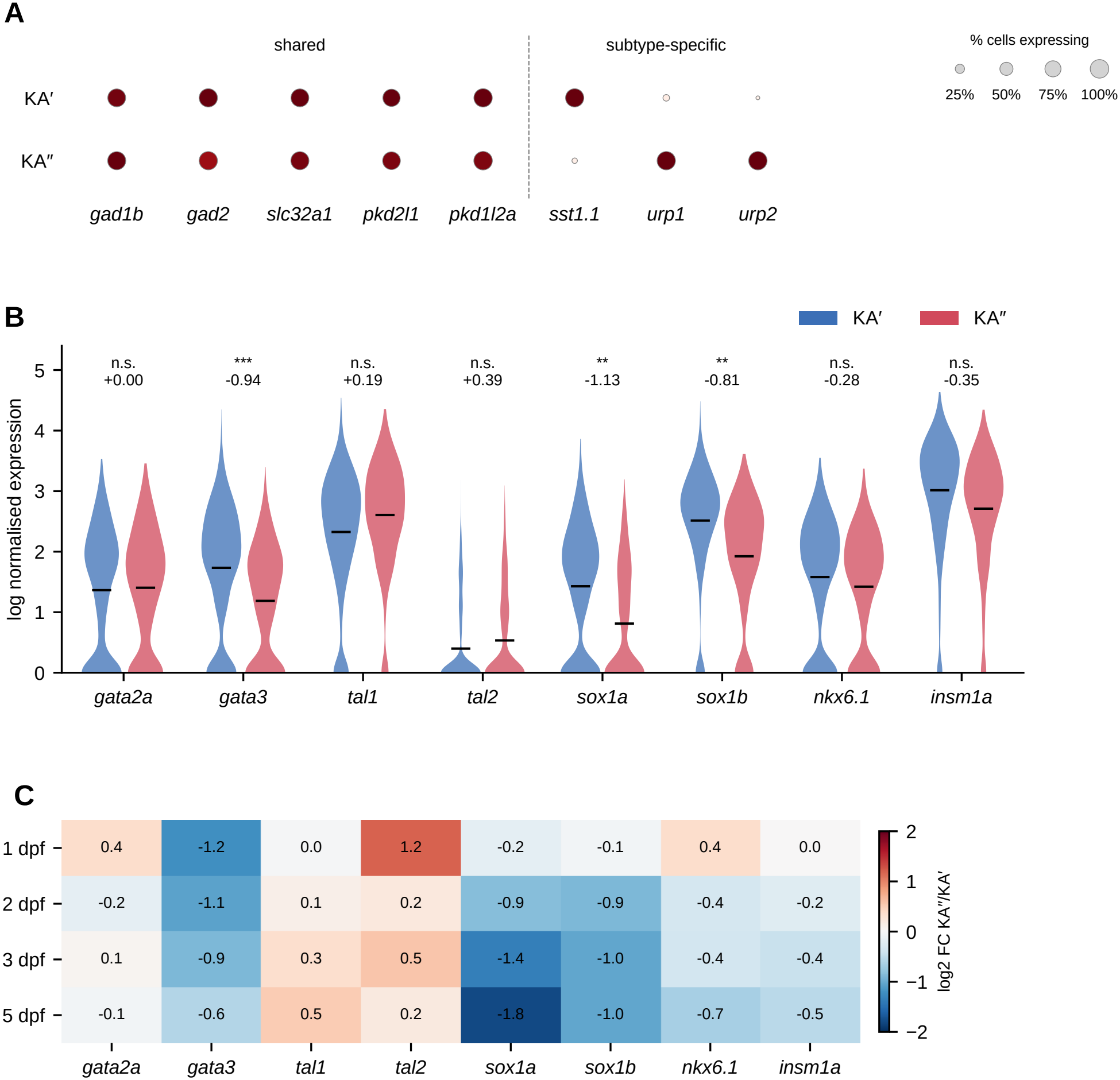
Shared TFs and terminal identity genes in KA′ and KA″ neurons. All panels show the 3,003 KA neurons of the *sox1a:eGFP* dataset (n=2,074 KA′ and 929 KA″ cells; one sequencing library per stage). (A) GABAergic (*gad1b*, *gad2*, *slc32a1*) and sensory (*pkd2l1*, *pkd1l2a*) genes show no significant difference between the subtypes, whereas neuropeptide genes differ. Dot size, fraction of expressing cells; colour, mean expression scaled per gene. (B) Expression of TFs shared by both KA subtypes. Horizontal bars, mean. Numbers give the log2 fold change KA″/KA′ from stage-paired pseudobulk analysis; ***, adjusted P < 0.001; **, P < 0.01; n.s., not significant. (C) Log2 fold change KA″/KA′ of the shared TFs at each stage.

### Shared TFs differ in level for *gata3* and *sox1a/b*, but not for *gata2a*, *tal1* and *tal2*

We next compared the TFs known to be expressed in both KA subtypes (Fig. 2B,C). In this comparison, percentages give the fraction of KA′ versus KA″ cells that express a gene, log2 fold changes compare KA″ with KA′ (negative values, higher in KA′) and P values are adjusted for multiple testing. *gata2a* (70% versus 76% of cells; log2 fold change 0.00, adjusted P = 1.0), *tal1* (89% versus 95%; +0.19, P = 0.83) and *tal2* (28% versus 39%; +0.39, P = 0.57) showed no statistically significant subtype difference in this analysis, as did *nkx6.1* and *insm1a*. In contrast, *gata3* was expressed at about two-fold higher levels in KA′ (−0.94, P = 3.2×10⁻⁴), and this difference was present at all four stages (Fig. 2C). *sox1a* (−1.13, P = 1.4×10⁻^3^) and *sox1b* (−0.81, P = 9.9×10⁻^3^) were also higher in KA′; for these genes the difference was absent at 1 dpf and increased with age, mainly because their expression declined in KA″ (Fig. 2C). *tal2* tended to be higher in KA″ at 1 dpf only (Fig. 2C). Thus, transcript abundance may contribute to the KA′-specific role of Gata3, but abundance alone does not provide a sufficient explanation for the different reported requirements of Gata2a, Tal1 and Tal2.

### KA″ neurons retain a floor-plate-associated transcriptional signature

We then searched all TFs for differences between the subtypes (Fig. 3A; Table S3). In total, 45 TFs were higher in KA″ and 29 in KA′. The difference was asymmetric. KA″ neurons expressed several TFs that were virtually absent from KA′, most prominently the floor-plate factors *foxa2* (87% versus 1%), *nkx2.2a* (52% versus 1%) and *nkx2.2b* (51% versus 1%), together with *sox13*, *foxp2*, *sox5*, *arid3a* and *myca* (Fig. 3A,B). In contrast, we did not identify a comparably exclusive and persistent KA′-associated TF in the sampled stages. The TFs higher in KA′ were either expressed in both subtypes at different levels (*her6*, *sox1a*, *hoxb8a*, *smad1*, *sall2*) or were restricted to early stages, such as *zbtb16b* (55% of KA′ versus 15% of KA″ cells at 1 dpf; 3% and 1% at 3 dpf) and *tcf21* (Fig. 3B). These findings indicate that KA″ neurons retain a recognisable floor-plate-associated transcriptional signature, whereas the KA′ signature is more strongly characterised by quantitative and stage-dependent differences in the examined TFs.

**Fig. 3.**
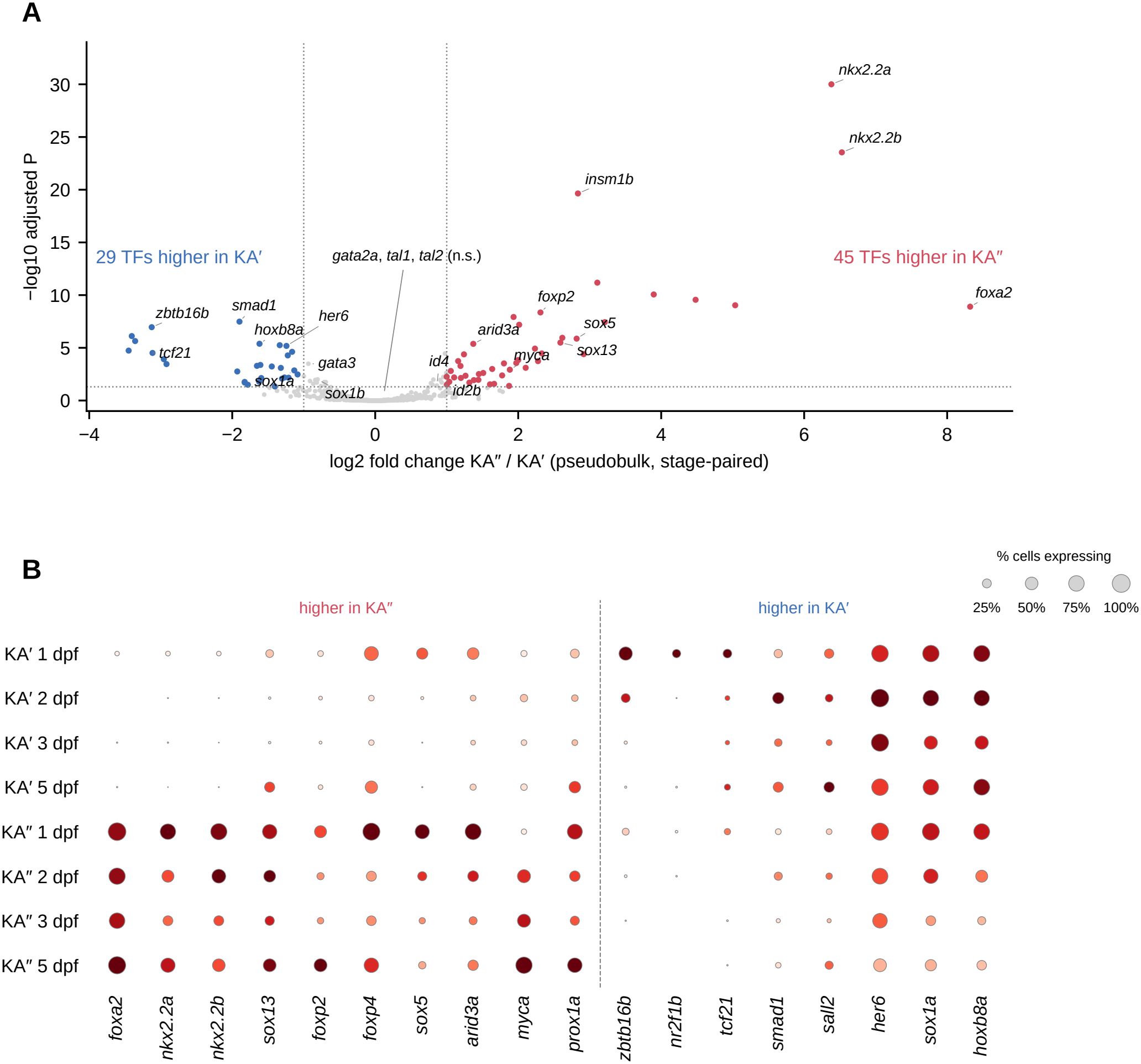
Transcription factors that differ between KA′ and KA″ neurons. All panels show the 3,003 KA neurons of the *sox1a:eGFP* dataset (n=2,074 KA′ and 929 KA″ cells; one sequencing library per stage). (A) Volcano plot of 641 tested TFs (stage-paired pseudobulk DESeq2). Coloured dots, adjusted P < 0.05 and |log2 fold change| > 1. TFs with adjusted P < 0.05 but |log2 fold change| ≤ 1, such as *gata3* (−0.94; Fig. 2B), are not coloured. (B) Expression of selected TFs per subtype and stage. Dot size, fraction of expressing cells; colour, mean expression scaled per gene.

### Distinct bHLH inhibitors and repressors accompany the shared TFs in the two subtypes

Because levels alone did not explain the different requirements for Gata2a, Tal1 and Tal2, we asked whether known inhibitors or cofactors of these TFs differ between the subtypes (Fig. 4A). The Id proteins, which inhibit bHLH factors such as Tal1 and Tal2 by sequestering their E-protein partners (Benezra et al., 1990), were higher in KA″: *id4* (49% versus 72% of cells; P = 0.038) and *id2b* (13% versus 29%; P = 0.037), as was the Hes-family factor *hes6* (23% versus 46%; P = 1.6×10⁻^3^). The E-proteins *tcf3b* and *tcf12* were expressed similarly in both subtypes. Conversely, the Hes1 orthologue *her6* was higher in KA′ (91% versus 69%; P = 6.6×10⁻⁶), and the repressors *zbtb16b*, *sox21b* and *cbfa2t3*/ETO2, a corepressor of the Tal1 complex (Goardon et al., 2006), were detected mainly in KA′ cells at 1 dpf (Fig. 4A).

**Fig. 4.**
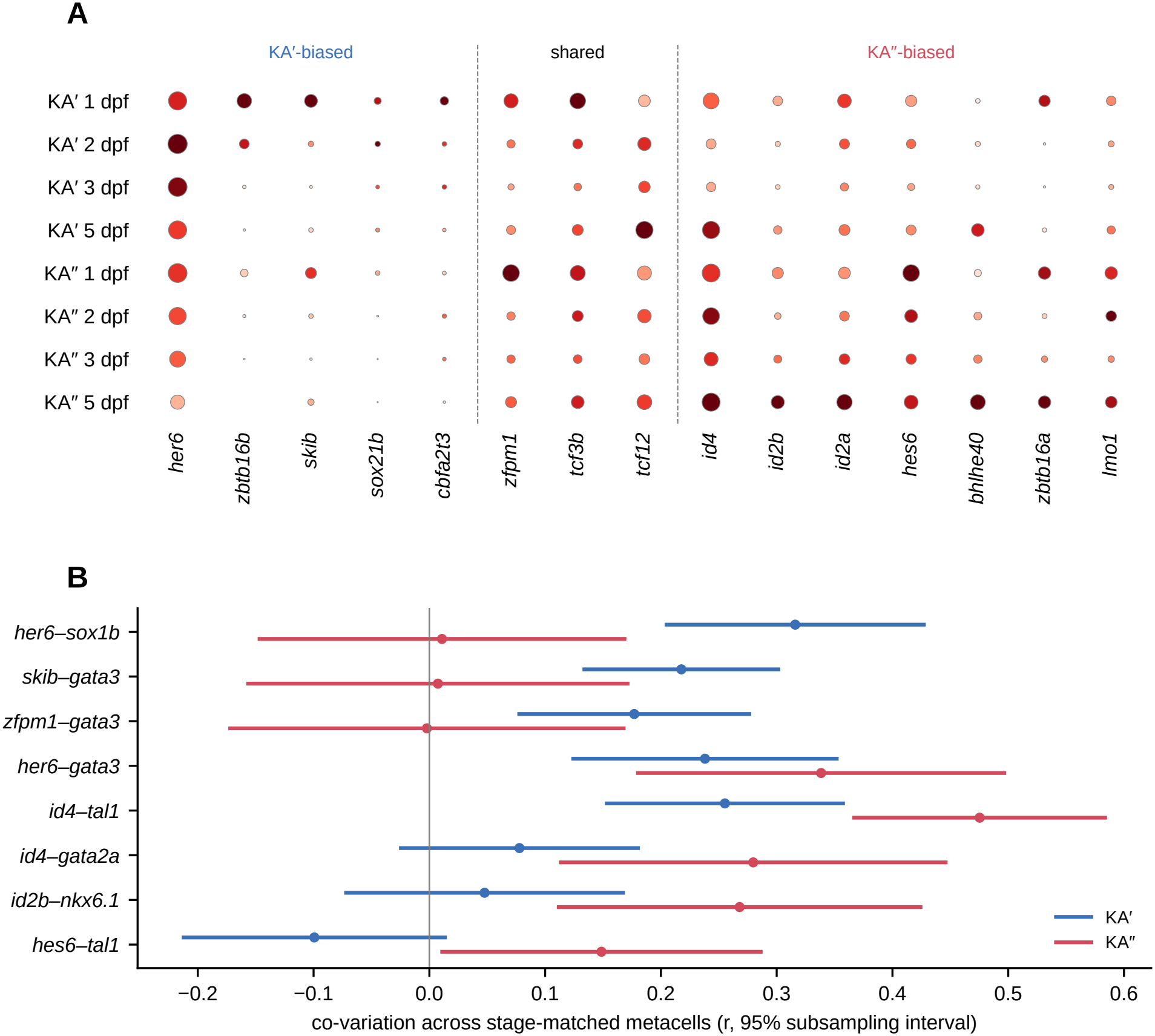
Inhibitors and repressors associated with the shared TFs differ between KA′ and KA″ neurons. All panels show the 3,003 KA neurons of the *sox1a:eGFP* dataset (n=2,074 KA′ and 929 KA″ cells; one sequencing library per stage). (A) Expression of selected repressors, inhibitors and E-protein partners per subtype and stage. Dot size, fraction of expressing cells; colour, mean expression scaled per gene. (B) Co-variation of inhibitors/repressors with shared TFs across stage-matched metacells, computed separately for KA′ (blue) and KA″ (red). Lines, 95% interval from 200 rounds of 80% subsampling; dots, interval midpoint.

To ask whether these factors are coordinated with the shared TFs, we measured their co-variation across stage-matched metacells (aggregates of transcriptionally similar cells from the same developmental stage; Baran et al., 2019; Bilous et al., 2024) within each subtype and estimated its uncertainty by repeated subsampling (Fig. 4B; Table S4). In KA″, *id4* co-varied with *tal1* (95% interval of the correlation coefficient, 0.37–0.58) and *gata2a* (0.11–0.45), and *id2b* with *nkx6.1* (0.11–0.42); these associations were significantly weaker in KA′ (P ≤ 0.02). *hes6* co-varied with *tal1* in KA″ but not in KA′ (P < 0.01). In KA′, *her6* co-varied with *sox1b* (0.20–0.43; no association in KA″, P < 0.01) and the corepressor *skib* with *gata3* (0.13–0.30; no association in KA″, P = 0.01). *her6* co-varied with *gata3* to a similar extent in both subtypes, and the association of the Gata cofactor *zfpm1*/FOG1 with *gata3* in KA′ did not reach significance (P = 0.07). The stronger association of *id4* was stage-dependent. *id4* was higher in KA″ than in KA′ mainly at 2 and 3 dpf (73% versus 26% and 51% versus 23% of cells), and at 1 dpf it co-varied with *tal1* in both subtypes. From 2 dpf onward, this association was stronger in KA″ than in KA′, with a significant difference at 5 dpf (P < 0.01; 3 dpf, P = 0.06; Fig. S2B,C; Table S1). Together, these associations identify candidate subtype-associated transcriptional modulators, although co-variation alone does not establish regulatory interactions or TF activity.

### The main differences are reproduced in an independent single-cell atlas

To test whether these results are specific to the *sox1a:eGFP* dataset, we analysed the KA neuron cluster (16–120 hpf) of Daniocell, a single-cell atlas of whole zebrafish embryos and larvae from 3.3 to 120 hpf (Sur et al., 2023), which was generated independently and without a transgenic selection. Of 333 KA cells, 159 were KA′ (*sst1.1*+) and 123 KA″ (*urp1*/*urp2*+); 51 immature or mixed cells were not assigned (Fig. S5A). As in the *sox1a:eGFP* data, the sub-clusters were assigned with the neuropeptide genes only. When the cells were instead assigned one by one (KA′, *sst1.1* without *urp1*/*urp2*; KA″, the reverse), *foxa2*, *nkx2.2a/b* and *foxp2* were again higher in KA″ and *gata3* and *her6* in KA′, and 68 of 70 TFs changed in the same direction as in the *sox1a:eGFP* data (Table S5c). Of the 74 TFs that differed between KA′ and KA″ in the *sox1a:eGFP* data, 69 were detected in Daniocell, and 68 of these changed in the same direction (correlation of fold changes between the two datasets, Spearman r = 0.87; Fig. S5B; Table S5). As in our data, *gata3* was lower in KA″ (log2 fold change −1.00, adjusted P = 0.03) and *her6* higher in KA′ (−1.24, P = 3×10⁻^3^); *foxa2*, *nkx2.2a/b* and *foxp2* were enriched in KA″; *gata2a*, *tal1* and *tal2* showed no detectable difference, nor did the GABAergic and sensory genes (Fig. S5C). *sox1a*, *sox1b*, *id4*, *id2b* and *hes6* changed in the same direction but did not reach significance in this smaller dataset. Among the co-variation patterns, the stronger association of *id4* with *gata2a* in KA″ was reproduced (P = 0.01), and *id4* co-varied with *tal1* in KA″ (95% interval 0.13–0.60; difference to KA′ P = 0.07). In contrast, the KA′-specific associations of *her6* with *sox1b* and of *skib* with *gata3* were not reproduced and should be regarded as tentative.

### Early precursor populations exhibit distinct expression patterns of shared KA transcription factors

Because our earliest sample (1 dpf) follows the birth of most KA″ neurons (Huang et al., 2012), we examined the specification phase in Daniocell, which includes spinal cord cells at 14, 16, 18, 21 and 24 hpf (Sur et al., 2023). Among 13,979 spinal cord cells up to 36 hpf, 890 expressed at least one of *gata3*, *tal1*, *gata2a* and *tal2*. Besides KA neurons (180 cells) and inhibitory interneurons (135 cells), these included 187 cells of the two lateral floor plate clusters and 52 cells of the *olig2*-expressing motor neuron cluster, that is, of the domains that give rise to KA″ and KA′ neurons. We classified the TF-expressing cells up to 24 hpf by their domain of origin: cells expressing *olig2* but none of the LFP markers *nkx2.2a*, *nkx2.2b*, *nkx2.9* and *foxa2* (pMN-marker-positive, n=51) and cells expressing at least one LFP marker but not *olig2* (LFP-marker-positive, n=139); cells expressing the V2 markers *vsx1* or *vsx2* or the V3 marker *sim1a* were excluded. pMN-marker-positive precursors preferentially expressed *gata3* (67%) and *tal1* (69%), and rarely *gata2a* (14%) and *tal2* (8%). Conversely, LFP-marker-positive precursors preferentially expressed *gata2a* (48%) and *tal2* (68%), and less often *gata3* (17%) and *tal1* (30%) (all P < 10⁻⁵, two-sided Fisher’s exact test; Fig. 5A; Table S6). The difference in *gata3* was largest at 14–16 hpf, when it was detected in 86% of pMN-marker-positive but in 8% of LFP-marker-positive precursors, whereas the difference in *tal2* was present at all time points (Fig. 5B). The same pattern was found when only neuronally committed precursors (*elavl3*+ or *neurod4*+) were considered, or when cells of the KA cluster, the medial floor plate and hindbrain motor neurons were excluded (Table S6). Because the precursor groups were selected for expression of the four TFs, we repeated the comparison with all pMN-marker-positive (n=859) and LFP-marker-positive (n=1,053) cells up to 24 hpf, without this selection. The fractions were low (0.1–5%), because most of these cells did not yet express the TFs, but *gata3* and *tal1* were again more frequent in pMN-marker-positive cells and *gata2a* and *tal2* in LFP-marker-positive cells (P from 0.02 to 5×10⁻¹⁴; Fig. S3F; Table S6). Of the 55 *olig2*-positive, TF-expressing cells, only four expressed *vsx1* or *vsx2*, and none of the remaining cells expressed the p2 progenitor marker *foxn4*, arguing against contamination by V2b precursors, which also express *gata3* and *tal1*. *id4* did not differ between the two precursor populations (25% versus 32% of cells). In vivo, hybridisation chain reaction RNA fluorescence in situ hybridisation (HCR RNA-FISH) at 16 hpf detected *gata3* and *tal1* in cells of both the *olig2:EGFP* (pMN) and the *nkx2.2a:GFP* (lateral floor plate) domains (Fig. S6), in agreement with the presence of these TFs in precursors of both origins; a quantitative comparison was not possible at this stage (see Discussion). In contrast, KA neurons that had already formed by 24 hpf expressed all four TFs in both subtypes (56–100% of cells; Fig. 5C), as did KA′ and KA″ neurons at 1 dpf in the *sox1a:eGFP* data (38–98% of cells). At the single-cell level, at least three of the four TFs were detected in 70% of KA′ and 83% of KA″ cells at 1 dpf, and all four in 31% and 50%; at later stages, at least three were detected in 33–81% of the cells (Fig. S3E). Because scRNA-seq misses many transcripts of weakly expressed genes, these values are lower limits. Thus, marker-defined early precursor populations exhibit different TF expression profiles that correspond to the distinct genetic requirements reported for KA′ and KA″ neurons. Differentiated KA neurons express a more overlapping repertoire. Because the analysis samples separate cells at successive stages rather than following individual lineages, it does not establish the order of TF activation. These data support a working model in which developmental origin, retained progenitor-associated factors, TF dosage and maturation state contribute to the regulatory context in which shared TFs operate.

**Fig. 5.**
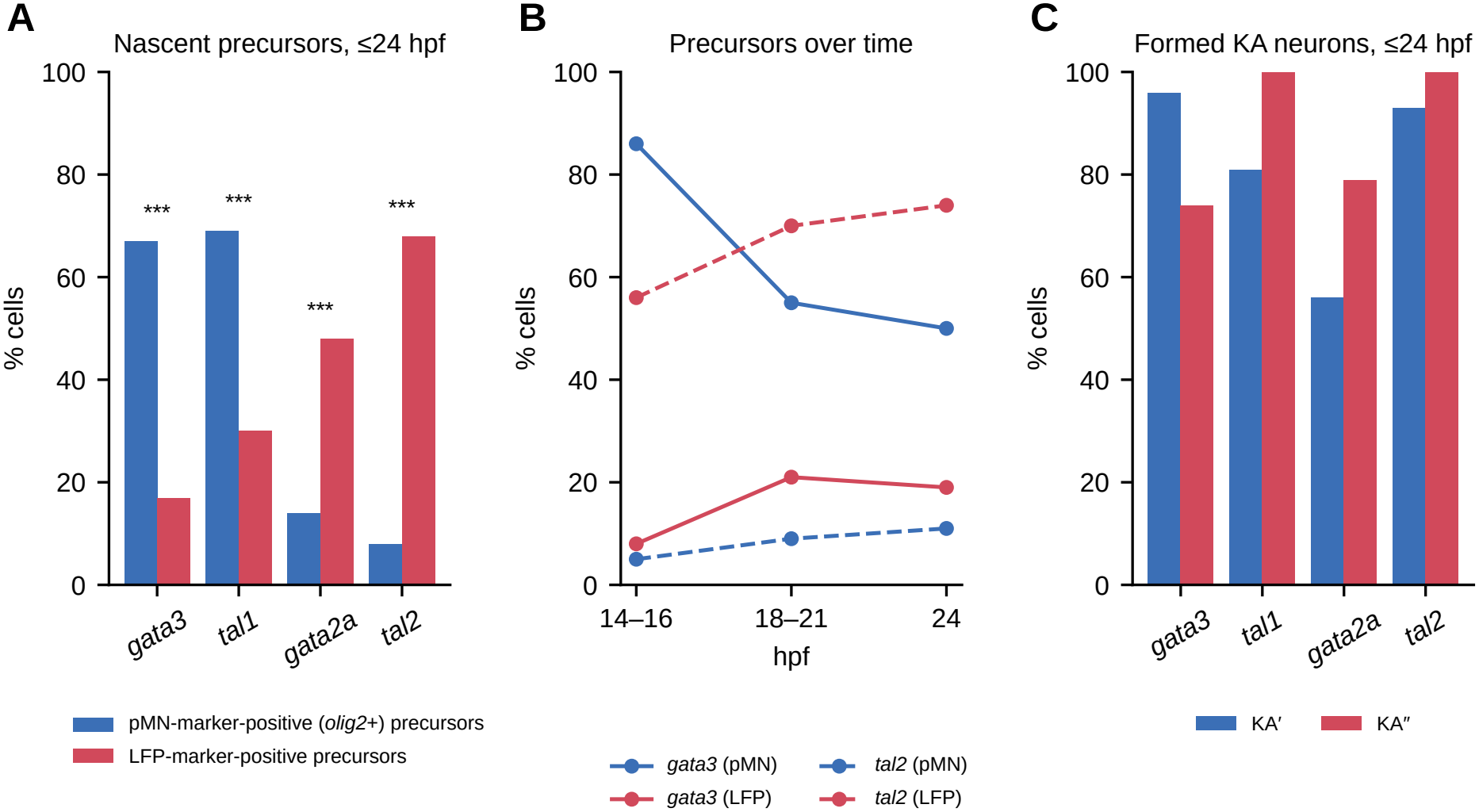
Expression of the shared TFs in marker-defined KA precursor populations. (A) Fraction of presumptive precursors (up to 24 hpf) expressing *gata3*, *tal1*, *gata2a* and *tal2* among pMN-marker-positive (*olig2*+, no LFP marker; blue; n=51) and LFP-marker-positive precursors (*nkx2.2a*, *nkx2.2b*, *nkx2.9* or *foxa2*+, no *olig2*; red; n=139) in the Daniocell atlas. ***, P < 0.001 (two-sided Fisher’s exact test). (B) Fraction of precursors expressing *gata3* (solid lines) and *tal2* (dashed lines) at 14–16, 18–21 and 24 hpf. (C) Fraction of already formed KA′ (blue; n=27) and KA″ (red; n=19) neurons of the Daniocell KA cluster (up to 24 hpf) expressing the four TFs.

## Discussion

KA′ and KA″ neurons are an example of two neuron types that reach a very similar identity (GABAergic, CSF-contacting and mechanosensory) while expressing the same TFs and using them differently (Yang et al., 2010; Andrzejczuk et al., 2018; Yang et al., 2020). Our quantitative single-cell comparison supports the possibility that regulatory context, rather than TF expression alone, contributes to these distinct genetic requirements. More generally, our data suggest that the combinatorial expression of TFs, which has been proposed to specify neuronal identity along the dorsoventral axis of the spinal cord (Jessell, 2000; Sagner and Briscoe, 2019), is not sufficient on its own to explain the development of these two subtypes; progenitor origin, TF dosage and the timing of differentiation also appear to contribute.

Our analysis of early presumptive precursors suggests a relationship between progenitor-domain identity and the differential deployment of shared KA transcription factors. pMN-marker-positive cells preferentially express *gata3* and *tal1*, whereas lateral floor plate-marker-positive cells preferentially express *gata2a* and *tal2.* This correspondence is notable because previous mutant analyses established the importance of Gata3 and Tal1 for KA′ development and of Gata2a and Tal2 for KA″ development (Yang et al., 2010; Andrzejczuk et al., 2018). Those genetic studies also identified dependencies among these TFs: loss of Tal1 or Gata3 in KA′ reduces expression of other shared factors, while Gata2a loss in KA″ affects *gata3* and *tal1* expression (Andrzejczuk et al., 2018); Gata2a has also been placed upstream of *tal2* in KA″ cells by morpholino knockdown (Yang et al., 2010). The present expression data, however, cannot determine whether the factors are activated sequentially within individual precursors or whether the genetic interactions are direct. We propose that differentiated KA neurons converge on an overlapping TF repertoire from distinct early transcriptional states, with developmental context potentially influencing which members of the repertoire are required for subtype specification (Fig. 6).

**Fig. 6.**
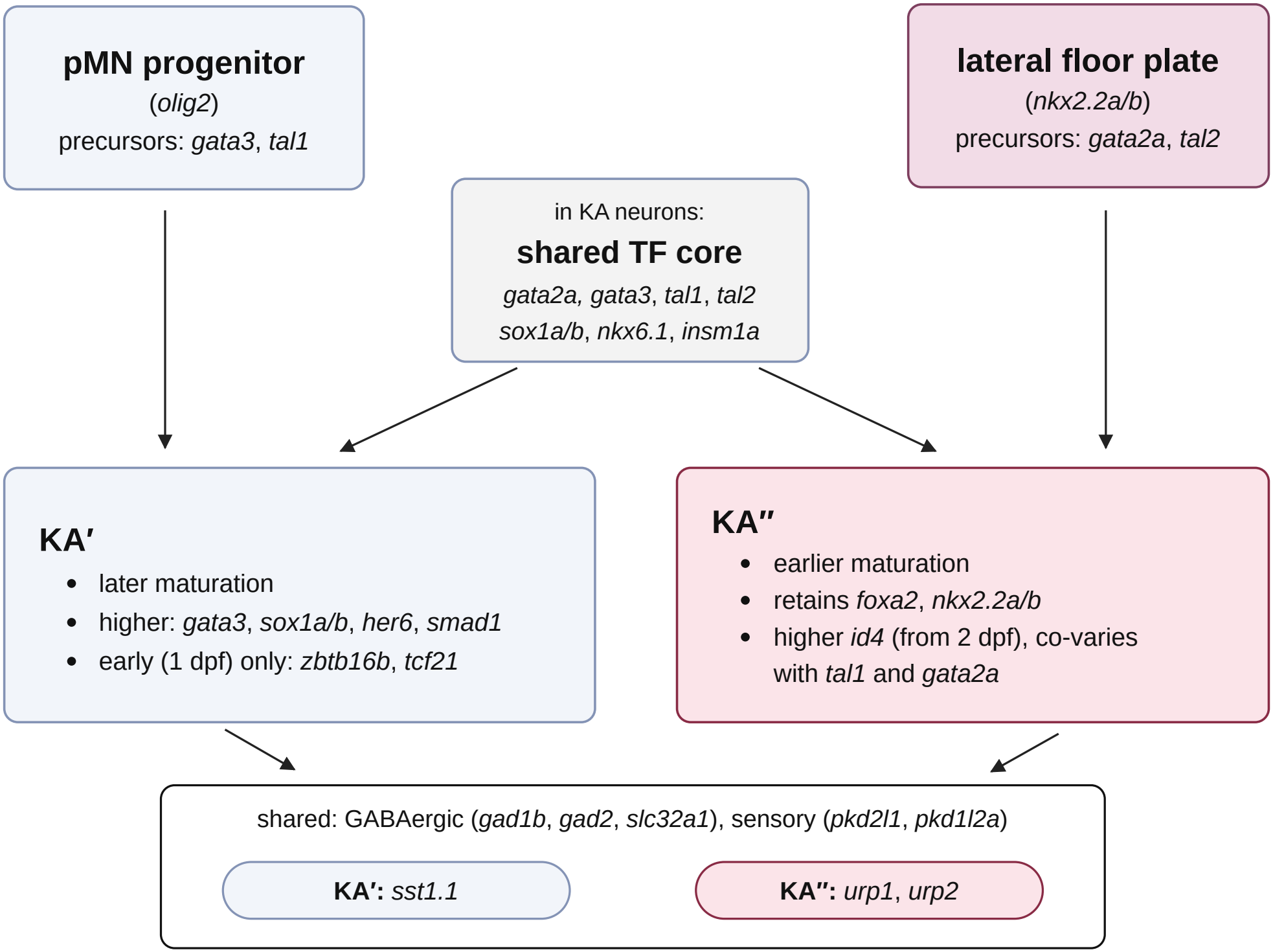
Model of the lineage-dependent use of a shared TF set in KA′ and KA″ neurons. Working model. pMN-associated (KA′) and LFP-associated (KA″) precursors preferentially express different members of a shared TF core (*gata3* and *tal1* versus *gata2a* and *tal2*), whereas differentiated KA neurons co-express all four; the order of TF activation within individual cells was not determined. In differentiated neurons, the shared core operates in a subtype-specific context of TF levels, retained lineage factors, timing of differentiation and inhibitors, leading to a shared GABAergic/sensory output and subtype-specific neuropeptides.

Beyond these early differences, the two subtypes differ in several further respects. First, expression levels differ for some, but not all, shared TFs. *gata3* is two-fold higher in KA′, consistent with the KA′-specific requirement of Gata3 (Yang et al., 2010; Andrzejczuk et al., 2018). In contrast, *gata2a*, *tal1* and *tal2* showed no significant subtype differences in this analysis, suggesting that transcript abundance alone is unlikely to explain all their reported subtype-specific requirements. Second, KA″ neurons retain the floor-plate TFs *foxa2* and *nkx2.2a/b*. Nkx2 factors act upstream of the Gata2a–Tal2 cascade in KA″ cells (Yang et al., 2010), and Foxa2 is a pioneer factor able to open chromatin (Cirillo et al., 2002). Their continued expression raises the possibility of subtype-associated differences in chromatin and cis-regulatory accessibility, which were not assessed here. Third, the two subtypes differ in inhibitors of the shared TFs. In KA″, *id4* and *id2b* are higher, and from 2 dpf onward the former co-varies more strongly with *tal1* and *gata2a* than in KA′. Because Id proteins inhibit bHLH factors by sequestering their E-protein partners (Benezra et al., 1990), Id4 could contribute to the transcriptional environment of differentiated KA″ neurons, although Tal1 activity was not measured. However, this stronger association was not yet present at 1 dpf, when most KA″ neurons are already born (around 16.5 hpf; Huang et al., 2012). It is therefore unlikely to explain why Tal1 is dispensable during KA″ specification (Andrzejczuk et al., 2018) and is more appropriately viewed as a candidate later-stage modulator than as an established determinant of initial specification. In KA′, the Hes-family repressor *her6* is consistently higher in both datasets; its association with *sox1b* was seen only in our data and remains tentative. Notch signalling, which acts through Hes/Her factors, has been reported to promote KA′ identity (reviewed in Yang et al., 2020) and controls the timing of KA″ formation (Huang et al., 2012). Fourth, the two subtypes appear to differ in the timing of their differentiation. At 1 dpf, KA″ neurons expressed their GABAergic, sensory and synaptic genes almost uniformly, whereas some KA′ neurons did not yet do so, consistent with the suggestion that ventral CSF-cNs differentiate before dorsal ones (Djenoune et al., 2017). Such a difference in timing may contribute to the distinct requirements of the shared TFs and should be considered when the two subtypes are compared at a given stage.

Similar mechanisms operate in other systems in which the same TF has different functions in different cell types. GATA1 requires its cofactor FOG-1 to drive erythroid and megakaryocytic differentiation, whereas mast cells express GATA factors but must down-regulate FOG-1 (Cantor et al., 2008). The activity of the TAL1/SCL complex in erythroid progenitors is set by the ratio between TAL1 and the corepressor ETO2 (Goardon et al., 2006). In the mouse hindbrain, serotonergic neurons share Gata factors, but Gata2 is required for rostral serotonergic neurons, whereas Gata3 contributes to the development of caudal raphe neurons, which arise from different rhombomeres (van Doorninck et al., 1999; Craven et al., 2004). In *C. elegans*, the terminal selector UNC-86 specifies different neuron classes together with different cofactors (Hobert, 2016). The shared KA factors belong to paralogous gene families, Gata2/Gata3 and Tal1/Tal2, and changes in the use of paralogues after gene duplication contribute to the diversification of related cell types, as shown for neuronal cell types in the hypothalamus of teleosts (Shafer et al., 2022). Gata and Tal family members also act together in haematopoietic cells, as described above, so that the context-dependent use of these factors is not restricted to neurons. In the zebrafish spinal cord, the dual origin of CSF-cNs gives rise to functionally distinct subtypes (Djenoune et al., 2017), and a shared temporal sequence of TFs is used in different spinal domains to diversify neuronal subtypes (Caudet Segarra et al., 2026). Lineage tracing in the mouse spinal cord further indicates that the progenitor of origin biases, but does not rigidly fix, neuronal fate (Gobeil et al., 2026 preprint). KA′ and KA″ neurons may therefore provide a vertebrate model for testing how distinct developmental histories shape the deployment of a shared TF repertoire.

We chose a single-cell approach because in vivo approaches did not allow us to address this question. The neuropeptide genes *sst1.1* and *urp1*/*urp2* distinguish KA′ from KA″ neurons, but they do not address how the two subtypes, which share TFs such as *gata2a*, *gata3*, *tal1*, *tal2*, *sox1a* and *sox1b* as well as their GABAergic genes, use these TFs differently. As noted in the Introduction, colorimetric RNA in situ hybridisation is not quantitative and did not reveal which of the shared genes is expressed at higher levels in one subtype than in the other. Quantitative single-molecule methods such as smFISH would be needed to compare transcript levels in individual KA′ and KA″ cells. We also used cis-regulatory element analysis and transgenesis to search for regulatory sequences of *gata2a*, *gata3* and *tal1* that are active preferentially in one subtype, but none of the elements we tested drove expression in KA neurons (Table S7). Single-cell transcriptomics therefore provided a way to compare the two subtypes quantitatively. To test our single-cell findings in vivo, we combined HCR RNA-FISH for *gata3* and *tal1* with the *olig2:EGFP* and *nkx2.2a:GFP* reporter lines at 16 hpf. Both TFs were detected in GFP-positive cells of both lines (Fig. S6), in agreement with the expression of the shared TF set in precursors of both progenitor domains. A quantitative test of the main prediction of this study, that pMN-derived precursors preferentially express *gata3* and *tal1* and lateral floor plate-derived precursors *gata2a* and *tal2*, was limited at this stage by the close position of neighbouring progenitor domains in the curved 16 hpf neural tube and by the expression of *gata3* and *tal1* in other spinal populations, as well as by the background signal of some HCR probes, which made the identification of positive cells less reliable.

Our study has several limitations. The primary *sox1a:eGFP* dataset contains one biological sample per developmental stage, limiting the assessment of biological variability in stage-adjusted pseudobulk comparisons. Differential-expression statistics are therefore interpreted alongside effect sizes, developmental consistency and concordance with the independent Daniocell atlas. The early precursor groups were assigned using transcriptional markers rather than direct lineage tracing, and cells were selected for expression of at least one of the four TFs under study (although the same differences were found without this selection); these features limit inference about progenitor populations as a whole and the temporal order of TF activation. The single-cell observations measure RNA rather than protein abundance or activity, while metacell co-variation does not establish physical or regulatory interactions. Some candidate associations were not reproduced in the independent atlas. Accordingly, our model describes a plausible developmental framework rather than a demonstrated mechanism. Future lineage-resolved expression analysis, perturbation of candidate modulators and genome-wide chromatin accessibility profiling of sorted precursors could distinguish among these possibilities.

## Materials and methods

### Data

Filtered gene-barcode matrices of *Tg(sox1a:eGFP)* scRNA-seq at 1, 2, 3 and 5 dpf (GEO GSE226494; samples GSM7077907–GSM7077910) were generated as described (Chen et al., 2023). Briefly, trunks and tails were dissociated, eGFP-positive cells were isolated by FACS and libraries were prepared with 10x Genomics Chromium chemistry and processed with Cell Ranger v6.1.2 against GRCz11 (Ensembl 104) with the eGFP sequence added.

### Zebrafish husbandry and transgenic lines

Embryos for HCR RNA-FISH (Fig. S6) were obtained from the transgenic lines *Tg(olig2:EGFP)vu12* (Shin et al., 2003) and *Tg(-8.5nkx2.2a:GFP)ia2* (Pauls et al., 2007), which were maintained at the European Zebrafish Resource Center (EZRC) at the Karlsruhe Institute of Technology (KIT). Adult fish, 6 to 12 months old, were used for breeding. Animal husbandry was carried out in accordance with permit guidelines under §11 TierSchG (Regierungspräsidium Karlsruhe, Aktenzeichen 35-9185.64/BH KIT). Fish were kept according to the European Society for Fish Models in Biology and Medicine (EuFishBioMed) guidelines (Aleström et al., 2020), and animal experimentation adhered to German animal protection standards, approved by the Government of Baden-Württemberg (Regierungspräsidium Karlsruhe, reference number 35-9185.81/G-126/22). Efforts were made to minimise animal distress and to reduce the number of animals. Embryos were raised at 28.5°C in E3 medium and staged according to Kimmel et al. (1995); all experiments were performed on embryos before 120 hpf, before the onset of independent feeding.

### HCR RNA-FISH and imaging

HCR RNA-FISH for *gata3* and *tal1* (Fig. S6) was performed on *Tg(olig2:EGFP)* (Shin et al., 2003) and *Tg(-8.5nkx2.2a:GFP)* (Pauls et al., 2007) embryos at 16 hpf. After dechorionation, embryos were fixed in 4% paraformaldehyde for 2 h at room temperature, dehydrated through a methanol series (25%, 50%, 75% and 100%) and stored overnight in 100% methanol at −20°C. Before HCR, embryos were rehydrated through a reverse methanol series and washed in PBS with Tween 20 (PTW). HCR probe sets for *tal1* and *gata3* were obtained from Molecular Instruments. After probe hybridisation and washes, the signal was amplified with the corresponding HCR hairpin amplifiers: B1 hairpins conjugated to Alexa Fluor 546 for *tal1* and B2 hairpins conjugated to Alexa Fluor 647 for *gata3*. All HCR steps followed the manufacturer’s protocol. GFP was detected by its native fluorescence. Images were acquired as z-stacks (z-step, 3 µm) on a Leica TCS SP8 laser-scanning confocal microscope (Leica Microsystems) with an HC PL APO CS2 40×/1.10 water-immersion objective, using identical settings for all samples. Images were processed in Fiji (Schindelin et al., 2012).

### Quality control, clustering and identification of KA neurons

Analyses were performed in Python with Scanpy 1.12 (Wolf et al., 2018). Cells with fewer than 400 detected genes or more than 10% mitochondrial reads were removed (21,426 cells retained). Counts were normalised to 10,000 per cell and log-transformed. The 3,000 most variable genes (selected per stage) were scaled and used for principal component analysis; a neighbourhood graph on 30 components was clustered with the Leiden algorithm (resolution 1.0; Traag et al., 2019). Clusters in which *pkd2l1* was detected in at least 50% of cells were classified as KA neurons (Fig. S1). Each KA cluster was assigned to KA″ if *urp1* was detected in more of its cells than *sst1.1*, and otherwise to KA′. Doublets were predicted per sample with Scrublet (Wolock et al., 2019; expected rate 6%) and removed. KA cells were re-embedded with UMAP (McInnes et al., 2018 preprint) for display (15 nearest neighbours on 30 principal components, random seed 0). Ambient haemoglobin transcripts were negligible in KA cells (median 0% of reads).

### Differential expression

Raw counts were summed per stage and subtype (eight pseudobulk samples). Genes detected in at least 5% of cells of either subtype were tested (mitochondrial and haemoglobin genes excluded) with PyDESeq2 0.5 (Love et al., 2014; Muzellec et al., 2023) using the design stage + subtype, with stage included as a covariate. Because there was one biological sample per stage, this model does not provide independent within-stage biological replication; its P values are treated as exploratory. P values were adjusted with the Benjamini–Hochberg procedure; genes with adjusted P < 0.05 and |log2 fold change| > 1 were considered different. TFs were annotated by mapping zebrafish gene symbols to the curated list of 1,839 human TFs distributed with pySCENIC (Aibar et al., 2017), removing paralog suffixes, followed by manual curation.

To test the robustness of the comparison, the DESeq2 analysis was repeated without the 1 dpf cells and without cycling cells. Cycling cells were defined as cells in which at least two of *mki67*, *top2a*, *pcna*, *cdk1*, *ccnb1* and *mcm2* were detected; S-phase and G2/M scores were also computed with the gene lists of Tirosh et al. (2016) mapped to their zebrafish orthologues (Scanpy score_genes_cell_cycle). Marker genes were ranked without DESeq2 as in scran’s findMarkers (Lun et al., 2016): within each stage, KA″ and KA′ cells were compared with the Wilcoxon rank-sum test, the area under the curve and the log2 ratio of mean normalised expression were recorded, and genes were ranked by their best rank in any stage, without asserting significance (Table S2b). Expression profiles were compared by the Pearson correlation of mean log-normalised expression over the 2,000 most variable genes (selected per stage) and over all TFs, between KA′ and KA″ at the same stage, between the two subtypes at different stages, and between KA neurons and every other Leiden cluster with at least 30 cells at that stage (clusters consisting mainly of KA cells were excluded). GO biological-process annotations of zebrafish genes were obtained from Ensembl (release 116, BioMart), and enrichment among the genes higher in each subtype was tested against all tested genes with a one-sided Fisher’s exact test and Benjamini–Hochberg correction (Table S2c). The additional analyses of the revision were performed with Scanpy 1.13.1 and PyDESeq2 0.7.0.

### Co-variation analysis

Because single-cell measurements of individual TFs are sparse, co-variation was computed on metacells. Within each stage and subtype, cells were grouped by k-means clustering on a 30-dimensional truncated SVD of genes detected in more than 10% of KA cells (approximately five cells per metacell), and expression was averaged. Metacell profiles were centred per stage to remove stage effects, and Pearson correlations between gene pairs were computed separately for KA′ and KA″. Uncertainty was estimated by 200 rounds of subsampling 80% of cells per stage without replacement; 95% subsampling intervals and two-sided empirical tail proportions for the difference between subtypes were derived from these distributions. The intervals reflect within-dataset resampling stability, not biological replicate uncertainty. For the stage-resolved analysis (Fig. S2C; Table S1), co-variation was computed in the same way separately for each stage.

### Replication in the Daniocell atlas

The Daniocell Seurat object (Daniocell2023_SeuratV4.rds; Sur et al., 2023; GEO GSE223922) was read without loading it into memory, by parsing the uncompressed R serialisation and extracting only the cells of cluster glia.30 (annotated Kolmer–Agduhr/CSF-contacting neurons) and glia.22 (lateral floor plate). Because the object contains log-normalised values only, counts were recovered as expm1(value) × total UMI / 10,000 (the recovered totals matched the stored totals exactly). KA cells were sub-clustered (Leiden) and sub-clusters assigned to KA′ (*sst1.1*+) or KA″ (*urp1*/*urp2*+); mixed or immature sub-clusters were excluded. For sub-clustering, the 2,000 most variable genes were scaled, and a neighbourhood graph (15 nearest neighbours) on 15 principal components was clustered with the Leiden algorithm (resolution 0.8); these settings recover the sub-clusters used here with an adjusted Rand index of 0.82. The assignments used are deposited with the code. Sub-clusters were assigned with the neuropeptide genes only, as in the *sox1a:eGFP* data: to KA′ if *sst1.1* was detected in at least 50% and *urp1* and *urp2* in at most 10% of cells, and to KA″ in the reverse case. In the two remaining sub-clusters (51 cells), both or neither were detected in many cells; these were considered mixed or immature. In a control analysis, cells were assigned one by one (KA′, *sst1.1* without *urp1*/*urp2*; KA″, *urp1* or *urp2* without *sst1.1*; 302 cells; Table S5c). Because the Daniocell KA cluster contains about ten times fewer cells than the *sox1a:eGFP* data, metacells of about three instead of five cells were used, to keep at least eight metacells per subtype and developmental window. Pseudobulk differential expression and co-variation were computed as above, using three developmental windows (18–34, 36–58 and 60–120 hpf) as pairing factor and metacells of approximately three cells.

### Analysis of KA precursors

All cells up to 36 hpf of the 17 Daniocell clusters annotated with the tissue ‘spinal cord’ and of the two spinal oligodendrocyte precursor clusters (glia.20 and glia.23) were extracted as described above (13,979 cells). Among cells up to 24 hpf, presumptive precursors were defined as cells with at least one detected *gata3*, *gata2a*, *tal1* or *tal2* transcript that expressed *olig2* but none of *nkx2.2a*, *nkx2.2b*, *nkx2.9* and *foxa2* (pMN-marker-positive), or at least one of these LFP markers but not *olig2* (LFP-marker-positive). Cells expressing *vsx1*, *vsx2* or *sim1a* were excluded. Proportions were compared with two-sided Fisher’s exact test. For the time course, precursors were grouped into 14–16, 18–21 and 24 hpf. Robustness was tested by additionally requiring *elavl3* or *neurod4* expression, by excluding cells of the KA cluster (glia.30), or by also excluding the medial floor plate (glia.15) and hindbrain motor neuron (glia.11) clusters. To test for a selection bias, all pMN-marker-positive and LFP-marker-positive cells up to 24 hpf were compared without the requirement for TF expression, with the same exclusions (Table S6).

### Statistical analysis

The single-cell analyses re-used published data, so no statistical method was used to choose the sample size. Differential expression was tested with PyDESeq2 on stage-paired pseudobulk samples, and P values were adjusted with the Benjamini–Hochberg procedure; because there was one biological sample per stage, these P values are treated as exploratory. Co-variation was estimated by 200 rounds of 80% subsampling, from which 95% intervals and two-sided empirical P values for the difference between subtypes were derived. These intervals describe the stability of the estimate within the dataset, not variability between biological samples. Proportions of precursors were compared with two-sided Fisher’s exact test, GO enrichment with one-sided Fisher’s exact test and Benjamini–Hochberg correction, and expression profiles with Pearson or Spearman correlation. Cell numbers are given in the figure legends and Table S1. No randomisation or blinding was used; the single-cell analyses were performed on published datasets, and the HCR images in Fig. S6 are qualitative.

### Use of generative AI

For the present study, all analyses were performed anew from the published count matrices (Chen et al., 2023). The generative AI assistant Claude (Anthropic) was used to proofread the English and to help write and run the analysis code for the re-analyses described here, including the analyses of KA neurons in the *sox1a:eGFP* data and of the Daniocell atlas. All analyses, code and text were reviewed and verified by the authors. The code is publicly available (see Data and resource availability), and its README states the use of the AI assistant.

## Acknowledgements

We thank the Farrell laboratory for making the Daniocell atlas publicly available, and the members of the Rastegar laboratory for discussions and suggestions on this manuscript. We also thank the Zebrafish Information Network (ZFIN) for the gene information used in this study (Bradford et al., 2022, 2026).

## Author contributions

Conceptualization: S.R.; Methodology: M.I.C., S.R.; Software: M.I.C., S.R.; Validation: M.I.C., S.R.; Formal analysis: M.I.C., S.R.; Investigation: S.P., M.K., M.T., M.I.C., S.R.; Resources: M.I.C., C.K., S.R.; Data curation: M.I.C., S.R.; Writing - original draft: S.R.; Writing - review & editing: S.P., M.K., M.T., M.I.C., C.K., S.R.; Visualization: S.R.; Supervision: S.R.; Project administration: S.R.; Funding acquisition: S.R.

## Data and resource availability

The raw data are available under GEO accession GSE226494 (Chen et al., 2023). The Daniocell data are available under GEO accession GSE223922 and at daniocell.nichd.nih.gov (Sur et al., 2023). Analysis code is publicly available at https://github.com/micosacak/KA_neurons and archived at Zenodo (https://doi.org/10.5281/zenodo.25294673).

## References

Aibar, S., González-Blas, C. B., Moerman, T., Huynh-Thu, V. A., Imrichova, H., Hulselmans, G., Rambow, F., Marine, J.-C., Geurts, P., Aerts, J. et al. (2017). SCENIC: single-cell regulatory network inference and clustering. Nat. Methods 14, 1083–1086.

Aleström, P., D’Angelo, L., Midtlyng, P. J., Schorderet, D. F., Schulte-Merker, S., Sohm, F. and Warner, S. (2020). Zebrafish: housing and husbandry recommendations. Lab. Anim. 54, 213–224.

Andrzejczuk, L. A., Banerjee, S., England, S. J., Voufo, C., Kamara, K. and Lewis, K. E. (2018). Tal1, Gata2a, and Gata3 have distinct functions in the development of V2b and cerebrospinal fluid-contacting KA spinal neurons. Front. Neurosci. 12, 170.

Baran, Y., Bercovich, A., Sebe-Pedros, A., Lubling, Y., Giladi, A., Chomsky, E., Meir, Z., Hoichman, M., Lifshitz, A. and Tanay, A. (2019). MetaCell: analysis of single-cell RNA-seq data using K-nn graph partitions. Genome Biol. 20, 206.

Benezra, R., Davis, R. L., Lockshon, D., Turner, D. L. and Weintraub, H. (1990). The protein Id: a negative regulator of helix-loop-helix DNA binding proteins. Cell 61, 49–59.

Bilous, M., Hérault, L., Gabriel, A. A., Teleman, M. and Gfeller, D. (2024). Building and analyzing metacells in single-cell genomics data. Mol. Syst. Biol. 20, 744–766.

Bradford, Y. M., Van Slyke, C. E., Ruzicka, L., Singer, A., Eagle, A., Fashena, D., Howe, D. G., Frazer, K., Martin, R., Paddock, H. et al. (2022). Zebrafish information network, the knowledgebase for *Danio rerio* research. Genetics 220, iyac016.

Bradford, Y. M., Ramachandran, S., Ruzicka, L., Van Slyke, C. E., Pich, C., Taylor, R., Muyskens, J. B., Howe, D. G., Martin, R., Paddock, H. et al. (2026). ZFIN 2026: updates to gene annotation pipelines, GRCz12tu, and JBrowse2. Genetics, iyag322.

Cantor, A. B., Iwasaki, H., Arinobu, Y., Moran, T. B., Shigematsu, H., Sullivan, M. R., Akashi, K. and Orkin, S. H. (2008). Antagonism of FOG-1 and GATA factors in fate choice for the mast cell lineage. J. Exp. Med. 205, 611–624.

Caudet Segarra, L., Sangster, K., Sagner, J., Kania, A. and Sagner, A. (2026). Evidence for chronological diversification of spinal neuron subtypes by a shared sequence of transcription factors. Sci. Adv. 12, eadz3075.

Chen, F., Köhler, M., Cucun, G., Takamiya, M., Kizil, C., Cosacak, M. I. and Rastegar, S. (2023). *sox1a:eGFP* transgenic line and single-cell transcriptomics reveal the origin of zebrafish intraspinal serotonergic neurons. iScience 26, 107342.

Cirillo, L. A., Lin, F. R., Cuesta, I., Friedman, D., Jarnik, M. and Zaret, K. S. (2002). Opening of compacted chromatin by early developmental transcription factors HNF3 (FoxA) and GATA-4. Mol. Cell 9, 279–289.

Craven, S. E., Lim, K. C., Ye, W., Engel, J. D., de Sauvage, F. and Rosenthal, A. (2004). Gata2 specifies serotonergic neurons downstream of sonic hedgehog. Development 131, 1165–1173.

Crowell, H. L., Soneson, C., Germain, P.-L., Calini, D., Collin, L., Raposo, C., Malhotra, D. and Robinson, M. D. (2020). muscat detects subpopulation-specific state transitions from multi-sample multi-condition single-cell transcriptomics data. Nat. Commun. 11, 6077.

Cucun, G., Köhler, M., Pfitsch, S. and Rastegar, S. (2024). Insights into the mechanisms of neuron generation and specification in the zebrafish ventral spinal cord. FEBS J. 291, 646–662.

Dessaud, E., McMahon, A. P. and Briscoe, J. (2008). Pattern formation in the vertebrate neural tube: a sonic hedgehog morphogen-regulated transcriptional network. Development 135, 2489–2503.

Djenoune, L., Khabou, H., Joubert, F., Quan, F. B., Nunes Figueiredo, S., Bodineau, L., Del Bene, F., Burckle, C., Tostivint, H. and Wyart, C. (2014). Investigation of spinal cerebrospinal fluid-contacting neurons expressing PKD2L1: evidence for a conserved system from fish to primates. Front. Neuroanat. 8, 26.

Djenoune, L., Desban, L., Gomez, J., Sternberg, J. R., Prendergast, A., Langui, D., Quan, F. B., Marnas, H., Auer, T. O., Rio, J.-P. et al. (2017). The dual developmental origin of spinal cerebrospinal fluid-contacting neurons gives rise to distinct functional subtypes. Sci. Rep. 7, 719.

Gerber, V., Yang, L., Takamiya, M., Ribes, V., Gourain, V., Peravali, R., Stegmaier, J., Mikut, R., Reischl, M., Ferg, M. et al. (2019). The HMG box transcription factors Sox1a and Sox1b specify a new class of glycinergic interneuron in the spinal cord of zebrafish embryos. Development 146, dev172510.

Goardon, N., Lambert, J. A., Rodriguez, P., Nissaire, P., Herblot, S., Thibault, P., Dumenil, D., Strouboulis, J., Romeo, P. H. and Hoang, T. (2006). ETO2 coordinates cellular proliferation and differentiation during erythropoiesis. EMBO J. 25, 357–366.

Gobeil, S. A., Da Silveira Neto, F., Silvestrelli, G., Smits, M., Streicher, C., Cheung, G., Hippenmeyer, S. and Sweeney, L. B. (2026). Lineage origin of spinal cord cell type diversity. bioRxiv doi:10.64898/2026.02.12.705305

Hobert, O. (2016). A map of terminal regulators of neuronal identity in *Caenorhabditis elegans*. Wiley Interdiscip. Rev. Dev. Biol. 5, 474–498.

Huang, P., Xiong, F., Megason, S. G. and Schier, A. F. (2012). Attenuation of Notch and Hedgehog signaling is required for fate specification in the spinal cord. PLoS Genet. 8, e1002762.

Jalalvand, E., Alvelid, J., Coceano, G., Edwards, S., Robertson, B., Grillner, S. and Testa, I. (2022). ExSTED microscopy reveals contrasting functions of dopamine and somatostatin CSF-c neurons along the lamprey central canal. eLife 11, e73114.

Jessell, T. M. (2000). Neuronal specification in the spinal cord: inductive signals and transcriptional codes. Nat. Rev. Genet. 1, 20–29.

Kimmel, C. B., Ballard, W. W., Kimmel, S. R., Ullmann, B. and Schilling, T. F. (1995). Stages of embryonic development of the zebrafish. Dev. Dyn. 203, 253–310.

Love, M. I., Huber, W. and Anders, S. (2014). Moderated estimation of fold change and dispersion for RNA-seq data with DESeq2. Genome Biol. 15, 550.

Lun, A. T. L., McCarthy, D. J. and Marioni, J. C. (2016). A step-by-step workflow for low-level analysis of single-cell RNA-seq data with Bioconductor. F1000Research 5, 2122.

McInnes, L., Healy, J. and Melville, J. (2018). UMAP: uniform manifold approximation and projection for dimension reduction. arXiv doi:10.48550/arXiv.1802.03426

Muzellec, B., Teleńczuk, M., Cabeli, V. and Andreux, M. (2023). PyDESeq2: a python package for bulk RNA-seq differential expression analysis. Bioinformatics 39, btad547.

Orts-Del’Immagine, A., Cantaut-Belarif, Y., Thouvenin, O., Roussel, J., Baskaran, A., Langui, D., Koëth, F., Bivas, P., Lejeune, F.-X., Bardet, P.-L. et al. (2020). Sensory neurons contacting the cerebrospinal fluid require the Reissner fiber to detect spinal curvature in vivo. Curr. Biol. 30, 827–839.e4.

Park, H.-C., Shin, J. and Appel, B. (2004). Spatial and temporal regulation of ventral spinal cord precursor specification by Hedgehog signaling. Development 131, 5959–5969.

Pauls, S., Zecchin, E., Tiso, N., Bortolussi, M. and Argenton, F. (2007). Function and regulation of zebrafish nkx2.2a during development of pancreatic islet and ducts. Dev. Biol. 304, 875–890.

Petracca, Y. L., Sartoretti, M. M., Di Bella, D. J., Marin-Burgin, A., Carcagno, A. L., Schinder, A. F. and Lanuza, G. M. (2016). The late and dual origin of cerebrospinal fluid-contacting neurons in the mouse spinal cord. Development 143, 880–891.

Sagner, A. and Briscoe, J. (2019). Establishing neuronal diversity in the spinal cord: a time and a place. Development 146, dev182154.

Schäfer, M., Kinzel, D. and Winkler, C. (2007). Discontinuous organization and specification of the lateral floor plate in zebrafish. Dev. Biol. 301, 117–129.

Schindelin, J., Arganda-Carreras, I., Frise, E., Kaynig, V., Longair, M., Pietzsch, T., Preibisch, S., Rueden, C., Saalfeld, S., Schmid, B. et al. (2012). Fiji: an open-source platform for biological-image analysis. Nat. Methods 9, 676–682.

Shafer, M. E. R., Sawh, A. N. and Schier, A. F. (2022). Gene family evolution underlies cell-type diversification in the hypothalamus of teleosts. *Nat*. Ecol. Evol. 6, 63–76.

Shin, J., Park, H.-C., Topczewska, J. M., Mawdsley, D. J. and Appel, B. (2003). Neural cell fate analysis in zebrafish using olig2 BAC transgenics. Methods Cell Sci. 25, 7–14.

Squair, J. W., Gautier, M., Kathe, C., Anderson, M. A., James, N. D., Hutson, T. H., Hudelle, R., Qaiser, T., Matson, K. J. E., Barraud, Q. et al. (2021). Confronting false discoveries in single-cell differential expression. Nat. Commun. 12, 5692.

Sternberg, J. R., Prendergast, A. E., Brosse, L., Cantaut-Belarif, Y., Thouvenin, O., Orts-Del’Immagine, A., Castillo, L., Djenoune, L., Kurisu, S., McDearmid, J. R. et al. (2018). Pkd2l1 is required for mechanoception in cerebrospinal fluid-contacting neurons and maintenance of spine curvature. Nat. Commun. 9, 3804.

Sur, A., Wang, Y., Capar, P., Margolin, G., Prochaska, M. K. and Farrell, J. A. (2023). Single-cell analysis of shared signatures and transcriptional diversity during zebrafish development. Dev. Cell 58, 3028–3047.e12.

Tirosh, I., Izar, B., Prakadan, S. M., Wadsworth, M. H., Treacy, D., Trombetta, J. J., Rotem, A., Rodman, C., Lian, C., Murphy, G. et al. (2016). Dissecting the multicellular ecosystem of metastatic melanoma by single-cell RNA-seq. Science 352, 189–196.

Traag, V. A., Waltman, L. and van Eck, N. J. (2019). From Louvain to Leiden: guaranteeing well-connected communities. Sci. Rep. 9, 5233.

van Doorninck, J. H., van der Wees, J., Karis, A., Goedknegt, E., Coesmans, M., Rutteman, M., Grosveld, F. and De Zeeuw, C. I. (1999). GATA-3 is involved in the development of serotonergic neurons in the caudal raphe nuclei. J. Neurosci. 19, RC12.

Wolf, F. A., Angerer, P. and Theis, F. J. (2018). SCANPY: large-scale single-cell gene expression data analysis. Genome Biol. 19, 15.

Wolock, S. L., Lopez, R. and Klein, A. M. (2019). Scrublet: computational identification of cell doublets in single-cell transcriptomic data. Cell Syst. 8, 281–291.e9.

Yang, L., Rastegar, S. and Strähle, U. (2010). Regulatory interactions specifying Kolmer-Agduhr interneurons. Development 137, 2713–2722.

Yang, L., Wang, F. and Strähle, U. (2020). The genetic programs specifying Kolmer–Agduhr interneurons. Front. Neurosci. 14, 577879.

Zhang, J. M., Kamath, G. M. and Tse, D. N. (2019). Valid post-clustering differential analysis for single-cell RNA-seq. Cell Syst. 9, 383–392.e6.

