## Supplementary Figures S1-S6 for "Distinct developmental origins are linked to differential use of shared transcription factors in zebrafish cerebrospinal fluid-contacting neurons"

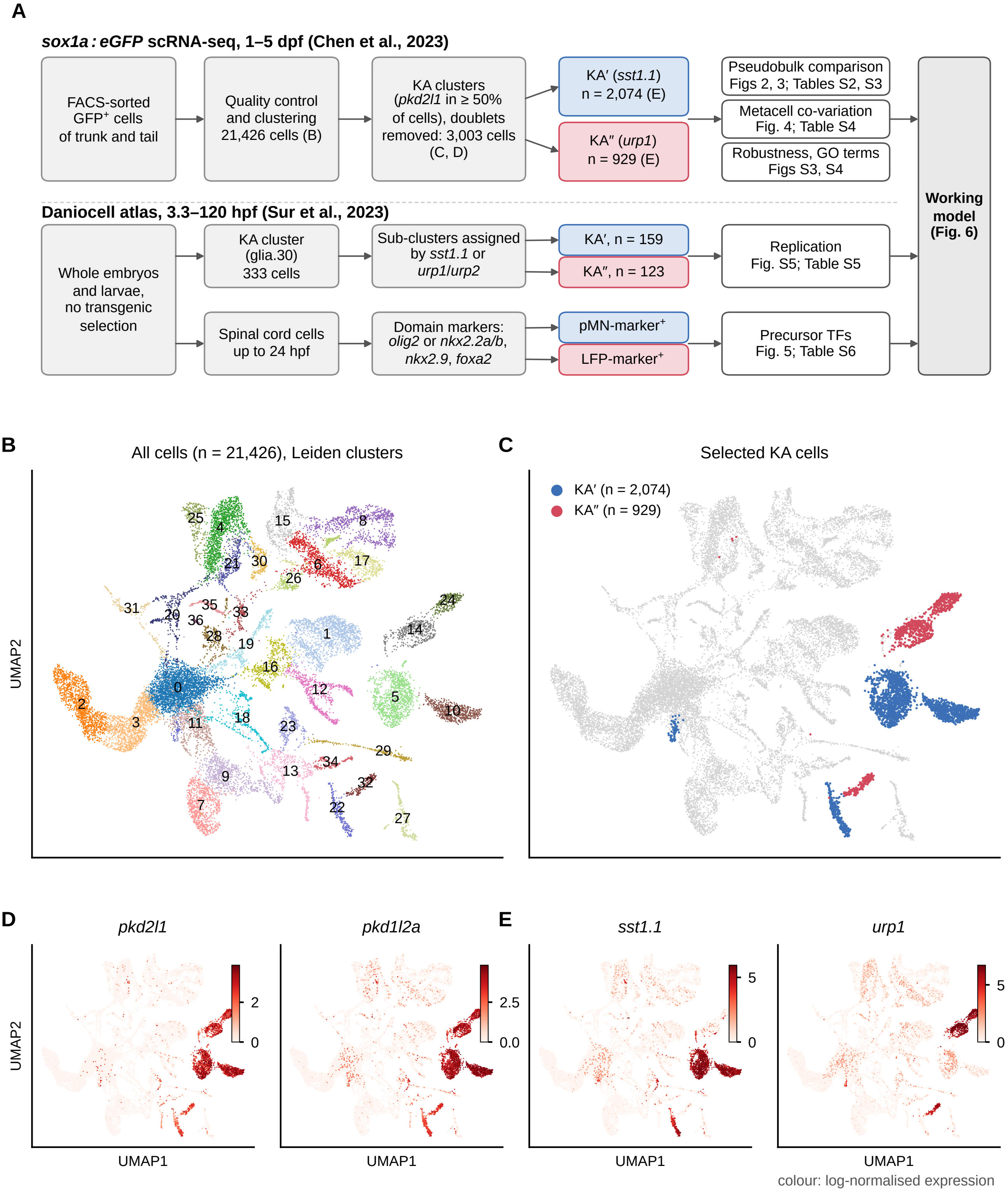

**Fig. S1. Analysis workflow and identification of KA neurons in the *sox1a:eGFP* single-cell dataset.** (A) Overview of the analysis. Top, *sox1a:eGFP* scRNA-seq data (Chen et al., 2023); bottom, Daniocell atlas (Sur et al., 2023). Each box gives the cell numbers and the figures and tables to which the step leads; blue, KA′; red, KA″; pMN, motor neuron progenitors; LFP, lateral floor plate. (B) UMAP of all cells that passed quality control (more than 400 detected genes, less than 10% mitochondrial reads; n=21,426 cells from 1, 2, 3 and 5 dpf), coloured by Leiden cluster (resolution 1.0). (C) The same UMAP with the selected KA neurons in colour: KA′ (blue, n=2,074) and KA″ (red, n=929); all other cells are grey. KA neurons were identified at the cluster level as clusters in which *pkd2l1* was detected in at least 50% of cells (74–100% in the KA clusters, at most 14% in all other clusters). A KA cluster was assigned to KA″ if *urp1* was detected in more of its cells than *sst1.1*, and otherwise to KA′. Putative doublets, identified with Scrublet separately for each stage, were removed (2.7% of KA cells). (D) Expression of the CSF-cN sensory genes *pkd2l1* and *pkd1l2a*, which mark both KA subtypes. (E) Expression of *sst1.1* (KA′) and *urp1* (KA″). Colour scales in D and E show log-normalised expression, capped at the 99th percentile of expressing cells.

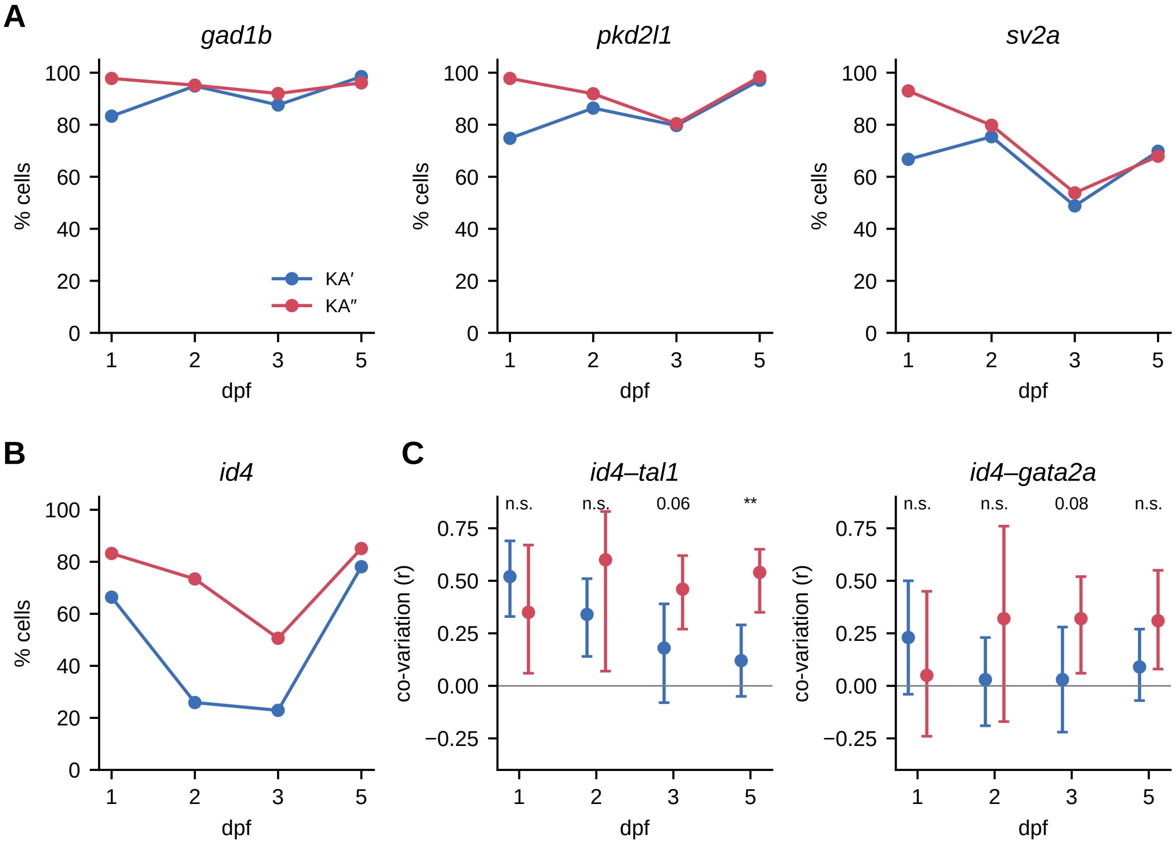



**Fig. S2. Stage-resolved differences between KA′ and KA″ neurons.** (A) Percentage of KA′ (blue) and KA″ (red) cells in which *gad1b*, *pkd2l1* and *sv2a* were detected at 1, 2, 3 and 5 dpf. (B) Percentage of cells expressing *id4*. (C) Co-variation of *id4* with *tal1* and *gata2a* across metacells, computed separately for each stage. Dots, median; bars, 95% interval of 200 rounds of 80% subsampling. Labels above each stage give the two-sided empirical P value for the difference between subtypes: **, $P < 0.01$; values between 0.05 and 0.1 are given as numbers; n.s., $P \geq 0.1$. Cell numbers (KA′/KA″): 1 dpf, 318/185; 2 dpf, 545/124; 3 dpf, 523/312; 5 dpf, 688/308. Values are listed in Table S1.

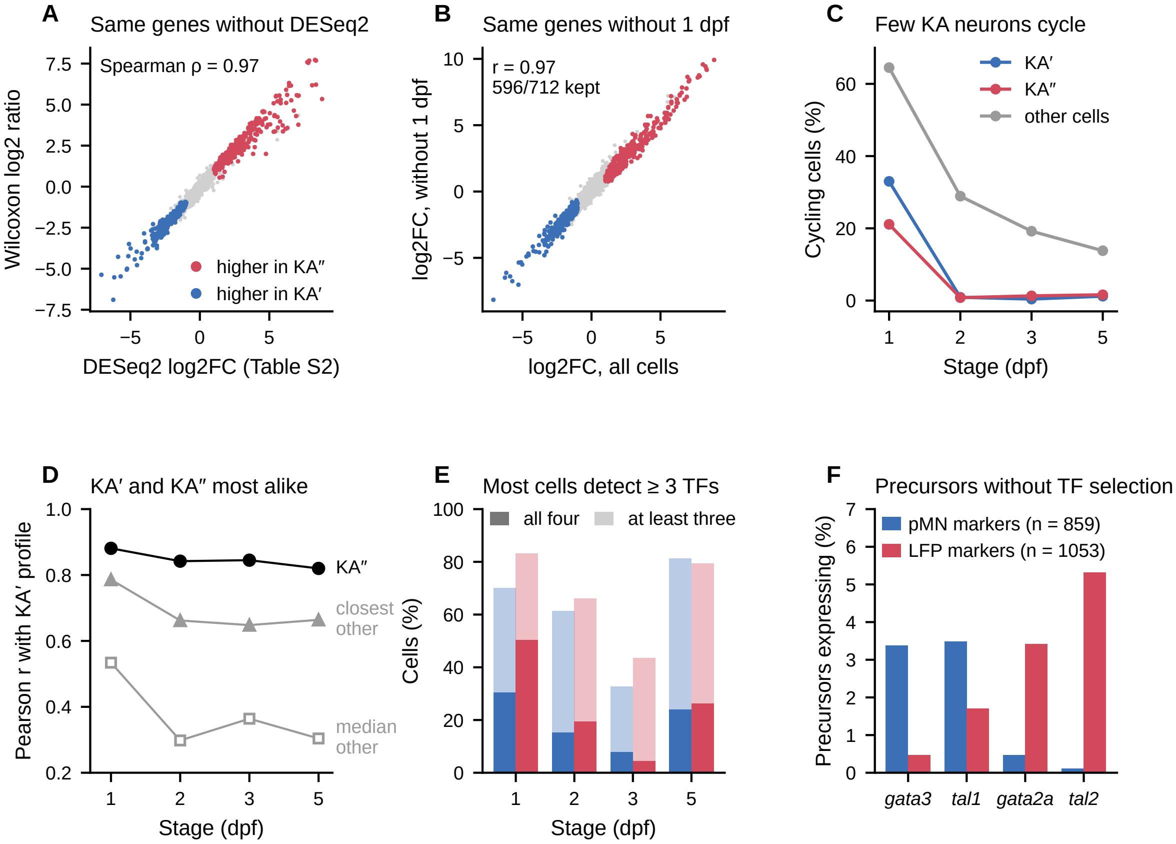


**Fig. S3. The KA′/KA″ comparison is robust to the choice of method and of cells.** (A) Log2 ratio KA″/KA′ from a Wilcoxon-based marker-gene ranking (mean over stages; Table S2b) against the DESeq2 log2 fold change (Table S2) for all 7,789 tested genes. Red and blue, genes higher in KA″ or KA′ in the DESeq2 analysis (adjusted $P < 0.05$, |log2 fold change| > 1). (B) DESeq2 log2 fold changes with all cells and without the 1 dpf cells; 596 of the 712 different genes remained different. (C) Percentage of cycling cells (at least two of *mki67*, *top2a*, *pcna*, *cdk1*, *ccnb1* and *mcm2* detected) in KA′, KA″ and all other cells. (D) Pearson correlation of the mean KA′ profile (2,000 most variable genes) with KA″, with the most similar other cluster and the median over all other clusters with at least 30 cells, at each stage. (E) Percentage of KA′ (blue) and KA″ (red) cells in which at least three (light) or all four (dark) of *gata2a*, *gata3*, *tal1* and *tal2* were detected. (F) Daniocell precursors up to 24 hpf without selection for TF expression: percentage of pMN-marker-positive (n=859) and LFP-marker-positive (n=1,053) cells expressing each TF (cells expressing *vsx1*, *vsx2* or *sim1a* and cells of the KA, medial floor plate and hindbrain motor neuron clusters excluded; Table S6). Cell numbers (KA′/KA″): 1 dpf, 318/185; 2 dpf, 545/124; 3 dpf, 523/312; 5 dpf, 688/308.

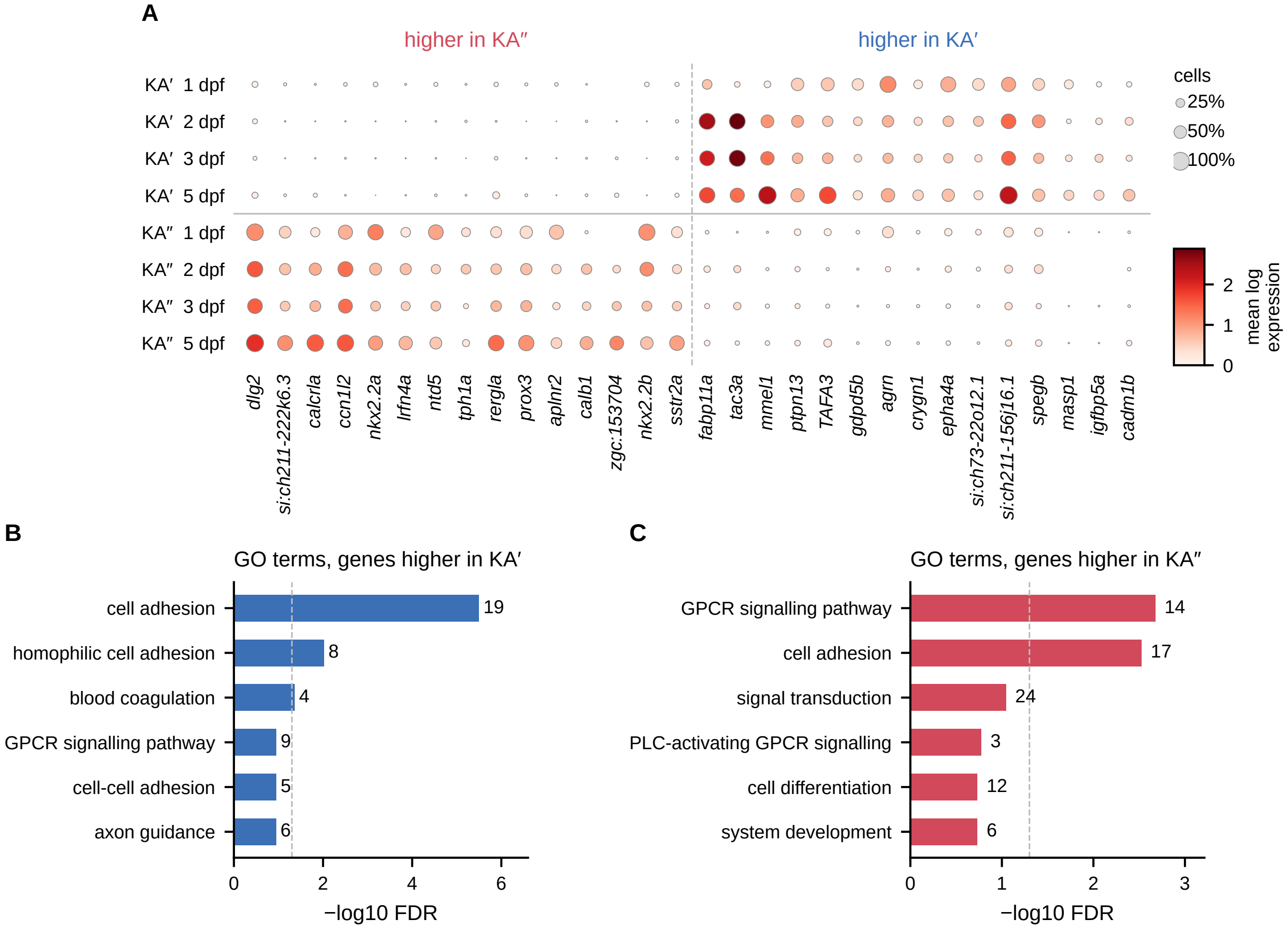



**Fig. S4. Genes that differ most between KA′ and KA″ neurons.** (A) Dot plot of the 15 genes with the lowest adjusted P value that are higher in KA″ (left) or KA′ (right), per subtype and stage; *sst1.1*, *urp1* and *urp2*, which were used to assign the subtypes, are not shown. Dot size, percentage of expressing cells; colour, mean log-normalised expression. (B,C) GO biological-process terms enriched among the genes higher in KA′ (B) or KA″ (C) (one-sided Fisher's exact test against all tested genes, Benjamini–Hochberg FDR; Ensembl 116 annotations; top six terms with FDR < 0.25). Numbers give the genes per term; dashed line, FDR = 0.05. GPCR, G protein-coupled receptor; PLC, phospholipase C.

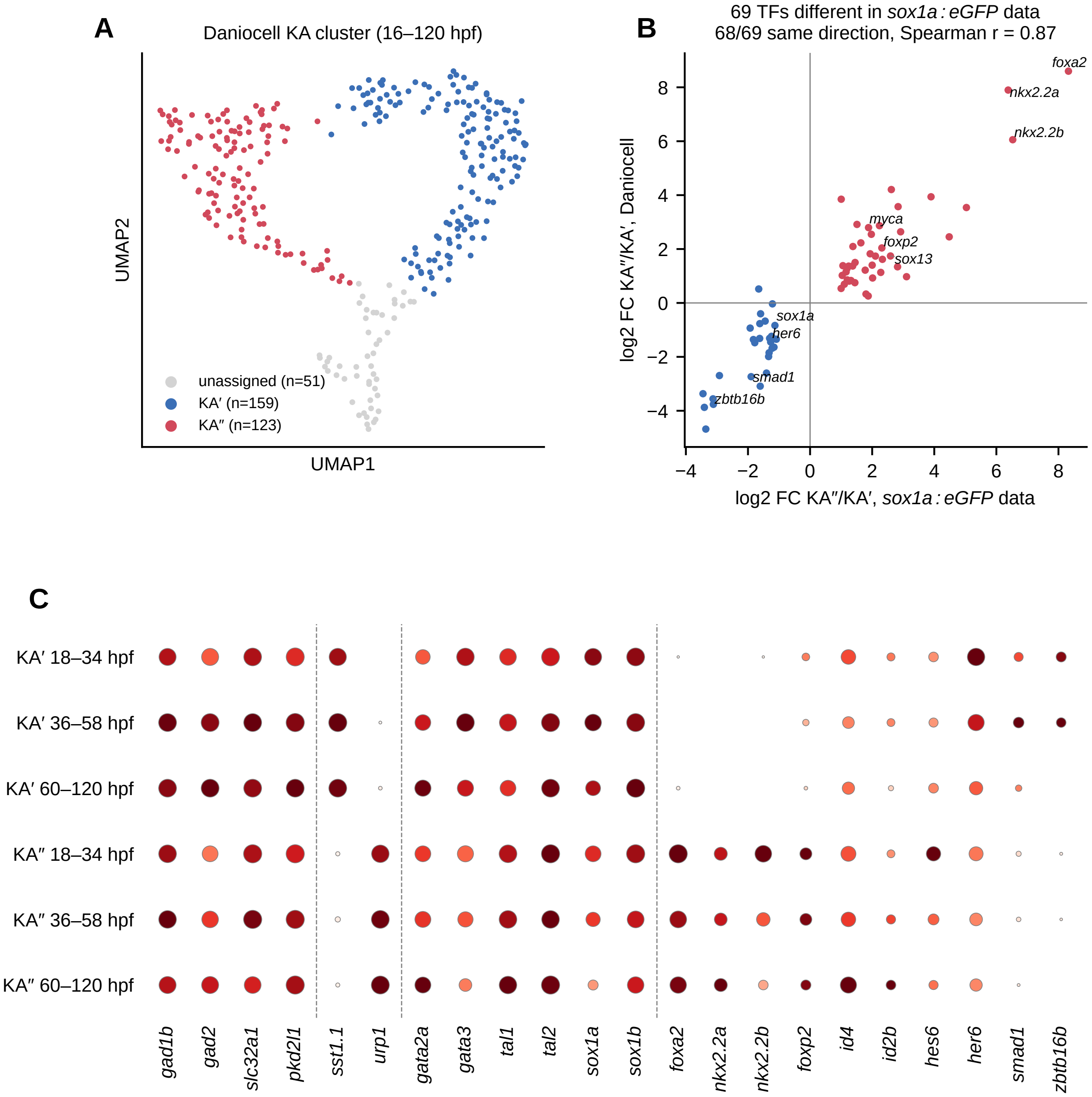


**Fig. S5. Replication in the Daniocell atlas.** (A) UMAP of the Daniocell KA neuron cluster (16–120 hpf; Sur et al., 2023). Sub-clusters were assigned to KA′ (*sst1.1*+; blue, n=159) or KA″ (*urp1*/*urp2*+; red, n=123); 51 immature or mixed cells were not assigned (grey). (B) Log2 fold change KA″/KA′ of the 69 TFs that differed between the subtypes in the *sox1a:eGFP* data (adjusted $P < 0.05$, $|\text{log2 fold change}| > 1$) and were detected in Daniocell, plotted against their log2 fold change in Daniocell (pseudobulk, adjusted for developmental stage). Red, higher in KA″; blue, higher in KA′ in the *sox1a:eGFP* data. 68 of the 69 TFs changed in the same direction (Spearman $r = 0.87$; Table S5). (C) Expression of GABAergic and sensory genes, subtype markers, shared TFs and subtype-biased TFs in KA′ and KA″ cells at 18–34, 36–58 and 60–120 hpf. Dot size, fraction of expressing cells; colour, mean expression scaled per gene.

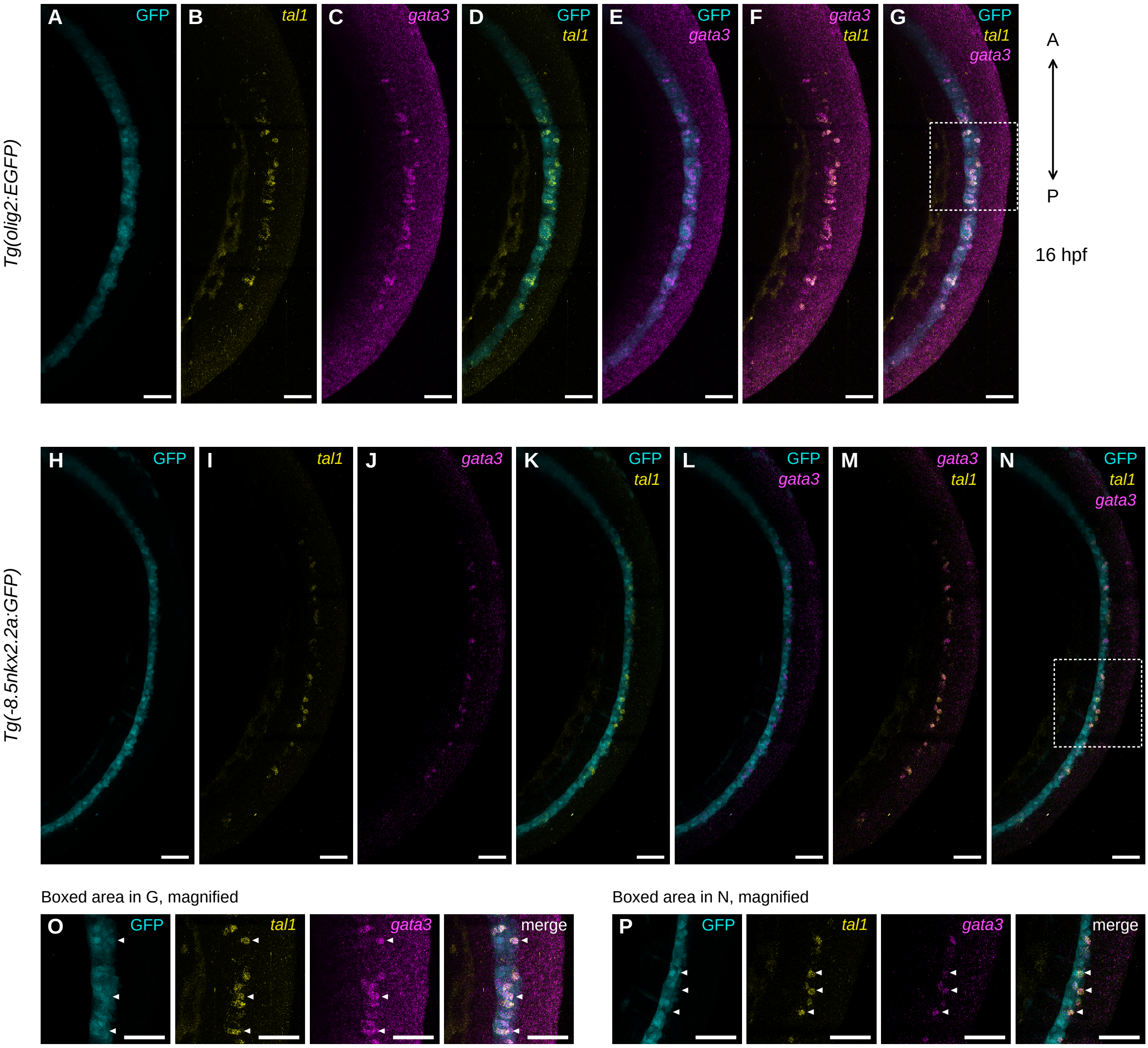



**Fig. S6. *gata3* and *tal1* are expressed in GFP-positive cells of both reporter lines at 16 hpf.** HCR RNA-FISH for *gata3* (magenta) and *tal1* (yellow) in *Tg(olig2:EGFP)* (A–G) and *Tg(-8.5nkx2.2a:GFP)* (H–N) embryos at 16 hpf, with GFP in cyan (native fluorescence). Lateral views of the spinal cord, anterior to the top; maximum intensity projections of 28 (*Tg(olig2:EGFP)*) and 26 (*Tg(-8.5nkx2.2a:GFP)*) confocal sections. (A,H) GFP; (B,I) *tal1*; (C,J) *gata3*; (D,K) GFP and *tal1*; (E,L) GFP and *gata3*; (F,M) *gata3* and *tal1*; (G,N) merge of the three channels. (O,P) Magnified views of the boxed areas in G and N. Arrowheads indicate examples of *gata3+ tal1+* cells in the GFP-positive domain. Scale bars: 50 µm.
